# Ultra-short-chain polyphosphate irrigation modulates host-pathogen interactions and improves survival in lethal intra-abdominal sepsis

**DOI:** 10.64898/2026.12.13.773699

**Authors:** Sanjiv K. Hyoju, Kamacay Cira, Carrie Rinker-Schaeffer, Jack Archer, Gray Spencer, Adam Kamel, Veerle Kuijk, Le Shen, Christopher Weber, Harry van Goor, Olga Zaborina, John C. Alverdy

## Abstract

Despite antibiotics, surgery and other methods of source control, lethal intra-abdominal sepsis persists and is most often a result of a visceral perforation complicated by the spillage of both virulent and resistant pathogens and normal intestinal microbiota into the otherwise sterile peritoneum. We modeled this problem in a clinically meaningful way and demonstrated that use of the appropriate antibiotics combined with source control surgery (i.e., laparotomy and peritoneal irrigation with normal saline) can prevent mortality in mice when the standard irrigation solution (normal saline) contains two ultra-short polyphosphate (polyPs) polymers (triphosphate- a 3-mer and hexametaphosphate- a 6-mer). Potential mechanisms of this response involve a direct effect of the polyPs to suppress bacterial virulence without affecting their growth, to improve local immune function as judged by peritoneal macrophage microbiocidal and phagocytic function and to enhance the efficacy of the antibiotics used to initially and subsequently treat the infection.

**GRAPHICAL ABSTRACT:** 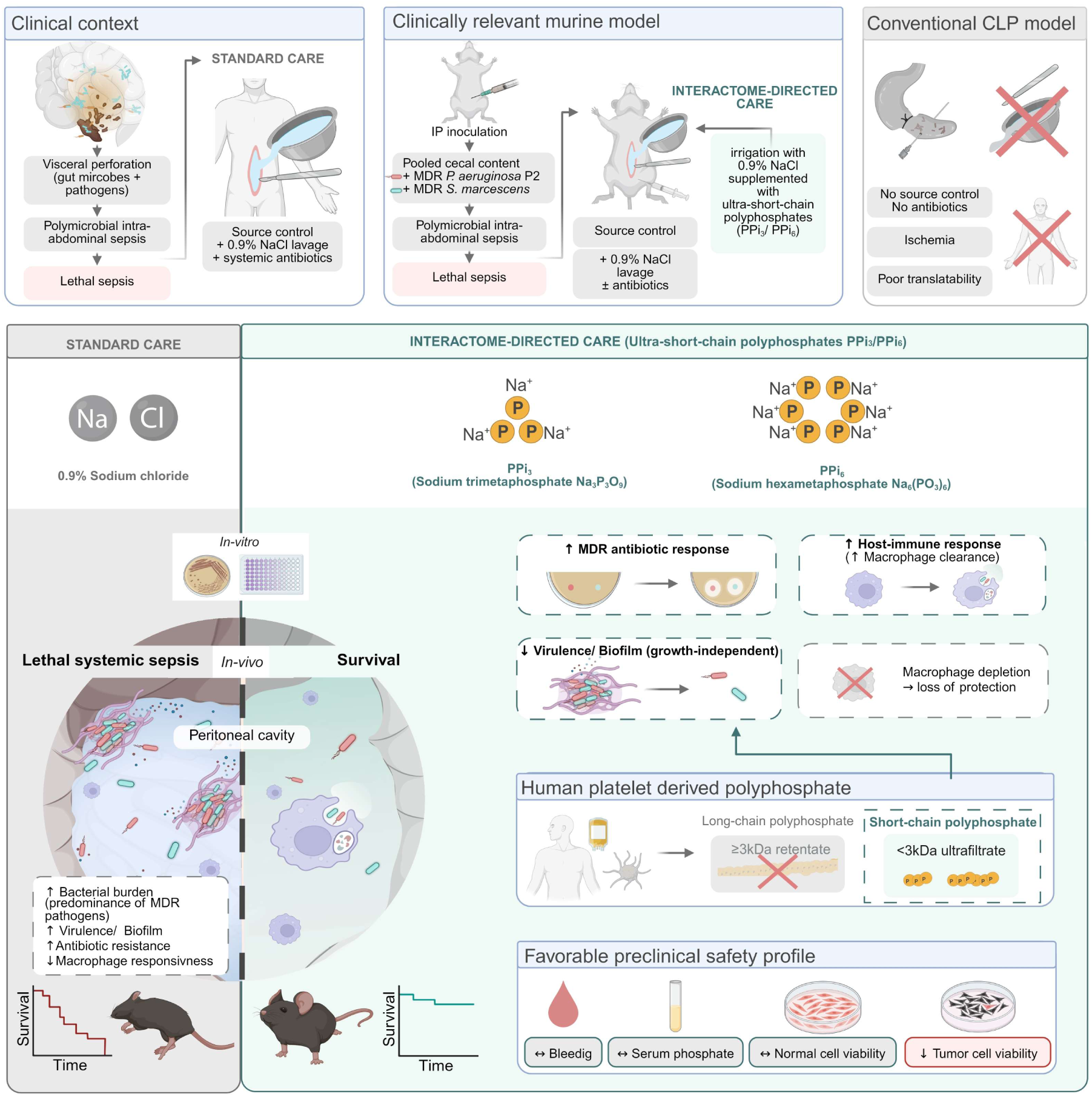

**Graphical abstract.** *Created in BioRender. Cira, K. (2027)* https://BioRender.com/2h2kbgr

**HIGHLIGHTS:**

- Ultra-short-chain polyphosphates (PPi_3_/PPi_6_) improve survival in lethal polymicrobial intra-abdominal sepsis.
- PPi_3_/PPi_6_ suppress bacterial virulence independent of bacterial growth and potentiate antibiotic activity against multidrug-resistant *P. aeruginosa* and *S. marcescens*.
- PPi_3_/PPi_6_ enhance peritoneal macrophage activity and confer macrophage-dependent protection against lethal intra-abdominal sepsis.
- PPi_3_/PPi_6_ exhibit a favorable preclinical safety profile as peritoneal lavage agents.

## INTRODUCTION

The continuum of human sepsis has been extremely challenging to model in animals as the timing of the various interventions, the application of source control and the antibiotics involved, are variables difficult to control ^1^. While the cecal ligation and puncture (CLP) model of sepsis is the standard model used to recreate human sepsis, despite its popularity, its ability to inform druggable targets in the human condition has been poor ^2,3,4,5^. Although useful to elucidate host-directed pathways of inflammation ^6^, without antibiotics or source control, molecular blockade right before or right after CLP will not benefit most humans with lethal sepsis as they present late after the fact and are treated aggressively ^2^. Not only are empiric and subsequent culture-directed antibiotics applied to patients, but also source control is generally achieved either surgically or otherwise. Finally, septic patients cannot be treated immediately before or right after the precipitating event ^7,8^. In fact, when patients present to an emergency room with sepsis, usually 4-24 hours following the onset of symptoms, they are immediately administered empirical antibiotics and following imaging, are then provided with some form of source control, i.e., surgery or percutaneous drainage of the infection ^9,10^. As a result, many argue against the continued use of CLP model as it does not incorporate the timing and application of the various elements of clinical care being applied to patients^1^. As an alternative, others have advocated the use of the cecal slurry model, consisting of intraperitoneal (IP) injection of pooled cecal contents from normal mice, as the infectious inoculum can be standardized and results are more consistent ^11^. Again, for this approach to be effective, agents must be given early or before the septic insult, and in general human pathogens relevant to the septic human are not involved ^8^. Similarly, although lipopolysaccharide-endotoxin (LPS) administration remains a popular approach to model and recapitulate the septic insult, its translation to the human condition is uncertain ^12–14^.

Around the world, in operating theaters and across multiple specialties, source control is often achieved surgically where infected tissues are drained or removed and then tissue spaces are irrigated with normal saline (0.9% NaCl), based the idea that this solution is physiologic ^15^. Even in elective surgery, tissues are often routinely irrigated to remove any residual blood, foreign material or inadvertently acquired contaminants ^16^. Yet despite several attempts at modification, additives to normal saline (i.e., antibiotics/antiseptics, immune enhancing agents), have produced mixed results supporting their use ^17,18^. In this report we demonstrate that supplementing the standard abdominal saline irrigation (lavage) solution with ultra-short-chain polyphosphates (polyPs) improves survival in a preclinical, lethal model of intra-abdominal sepsis. We provide evidence that adding ultra-short-chain polyPs to normal saline lavage, modulates host-pathogen interactions (i.e., the interactome) by suppressing the virulence of multi-drug resistant (MDR) strains of *Pseudomonas aeruginosa* P2 (*P. aeruginosa* 2) and *Serratia marcescens* (*S. marcescens*), enhancing host antimicrobial defense via macrophage microbiocidal and phagocytic function, and potentiating antibiotic sensitivity. The precise molecular mechanisms underlying these effects, particularly the role of polyP-mediated modulation of cellular bioenergetics, remain to be elucidated ^19^.

To recapitulate the clinical presentation and management of intra-abdominal sepsis, we developed a novel murine model involving the IP administration of a polymicrobial inoculum composed of pooled murine cecal contents supplemented with two Gram-negative pathogens known to contribute to adverse outcomes in human intra-abdominal sepsis, *P. aeruginosa* P2 and *Serratia S. marcescens* ^7,20–23^. Although both pathogens can independently induce lethal infection ^24,25^, their combination within a cecal slurry resulted in the most reproducible mortality. The model then incorporated antibiotic therapy and surgical source control through laparotomy and peritoneal lavage (i.e., irrigation). Definitive antibiotic treatment and surgical source control were delayed to reflect the usual temporal course of the clinical presentation and management of patients with intra-abdominal sepsis ^10^. Inclusion of highly virulent, multidrug resistant (MDR) pathogens, *P. aeruginosa* P2 and *S. marcescens*, was intended to recapitulate the severity of intra-abdominal sepsis associated with these organisms ^26^.

Our *in vitro* studies demonstrated that the two ultra-short-chain polyPs (3-mer (PPi_3_) and 6-mer (PPi_6_)) suppress the virulence of *P. aeruginosa* P2 and *S. marcescens* in a pathogen-specific manner. Cecal contents from healthy mice were included in the polymicrobial inoculum because commensal microbiota can enhance bacterial virulence without necessarily inducing mortality when administered alone ^27,28,29^. Given the central role of peritoneal macrophages in local antimicrobial defense and emerging evidence that their function can be modulated by ultra-short-chain polyPs ^30–32^, we investigated the contribution of our two specific ultra-short-chain polyPs to the survival benefit observed in this model. We therefore hypothesized that supplementing standard peritoneal lavage solutions with the two bioactive ultra-short-chain polyPs could modulate host-pathogen interactions and improve survival in lethal intra-abdominal sepsis.

## RESULTS

### Laparotomy and lavage with normal saline combined with ultra-short-chain polyphosphates PPi_3_ and PPi_6_ improves survival from lethal intra-abdominal sepsis in mice

While perforated appendicitis is the most common cause of intra-abdominal sepsis worldwide, perforated diverticulitis, peptic ulcer perforation and postoperative anastomotic leak can also present with intestinal spillage and be lethal when human pathogens are present ^33,34,35^. Using two highly virulent and MDR pathogens, *P. aeruginosa* P2 and *S. marcescens*, placed inside pooled mouse cecal contents, we reasoned that such an inoculum would be more representative of the high mortality rate observed when humans progress to lethal intra-abdominal sepsis ^26^.

To determine whether the addition of *P. aeruginosa* P2 and *S. marcescens* increased the lethality of the cecal slurry model, we compared survival following IP inoculation with cecal slurry alone or cecal slurry supplemented with both pathogens (**Fig. 1A**). Overall survival differed significantly among the three groups (log-rank *P* < 0.0001; **Fig. 1B**). Whereas all mice challenged with cecal slurry alone and treated with laparotomy and 0.9% NaCl lavage survived, MDR pathogen enrichment reduced 36-h survival to 30.0% (adjusted *P* = 0.0020; **Fig. 1B**). Supplementation of the lavage solution with 0.25% PPi_3_/PPi_6_ significantly improved survival to 59.3% (adjusted *P* = 0.0045; **Fig. 1B**). These findings demonstrate that the addition of *P. aeruginosa* P2 and *S. marcescens* increases the lethality of the cecal slurry model and provide evidence that PPi_3_/PPi_6_-supplemented lavage improves survival following polymicrobial infection.

**Figure 1.**
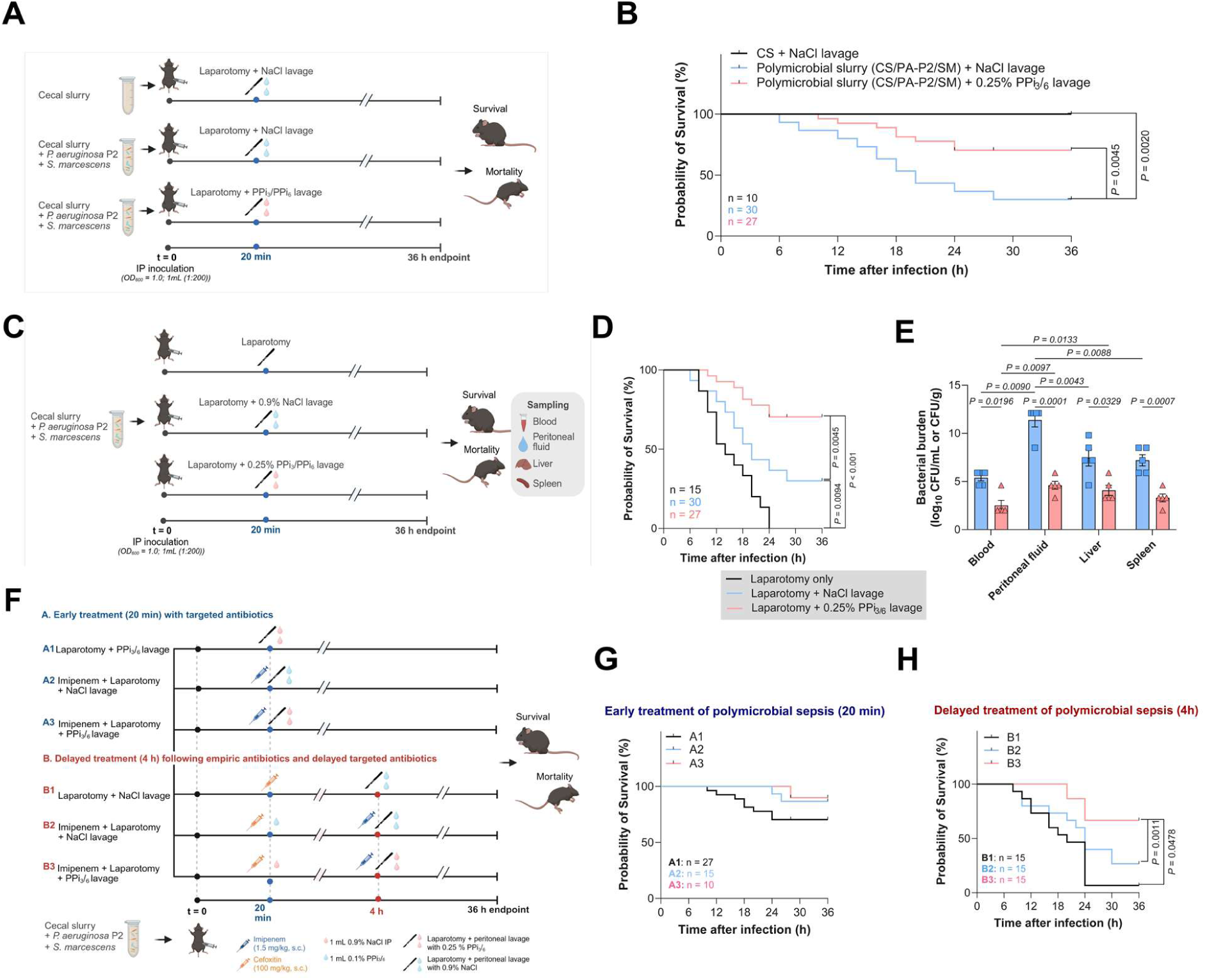
Ultra-short-chain polyphosphates PPi_3_/PPi_6_ improve survival and reduce bacterial dissemination in a clinically meaningful model of lethal polymicrobial intra-abdominal sepsis. (**A)** Schematic overview of the initial polymicrobial peritonitis experiment without antibiotic treatment. **(B)** Kaplan-Meier survival curves over 36 h of mice inoculated IP with cecal slurry alone followed by laparotomy and 0.9% NaCl lavage (n = 10; 2 replicates), polymicrobial slurry containing *P. aeruginosa* P2 and *S. marcescens* followed by laparotomy and 0.9% NaCl lavage (n = 30; 3 replicates), or polymicrobial slurry followed by laparotomy and 0.25% PPi_3_/PPi_6_ lavage (n = 27; 3 replicates). **(C)** Schematic overview of the murine polymicrobial sepsis model following IP polymicrobial inoculation, followed by laparotomy alone or laparotomy with peritoneal lavage using 0.9% NaCl or 0.25% PPi_3_/PPi_6_. **(D)** Kaplan-Meier survival curves of mice following IP inoculation with polymicrobial slurry and subsequent laparotomy only (n=15; pooled from 3 replicates), laparotomy with lavage using 0.9% NaCl (n=30; 6 replicates) or 0.25% PPi_3_/PPi_6_ (n=27, 3 replicates). **(E)** Bacterial burden in blood, peritoneal fluid, liver, and spleen following polymicrobial infection and lavage with 0.9% NaCl or 0.25% PPi_3_/PPi_6_. CFU were quantified after 48 h and expressed as log10 CFU/mL for fluids and log_10_ CFU/g for tissues (n = 5/group). **(F)** Schematic overview of early- and delayed-treatment protocols. **(G)** Kaplan-Meier survival curves over 36 h of mice infected IP with polymicrobial slurry and treated 20 min later with no antibiotic + 0.9% NaCl + 0.25% PPi_3_/PPi_6_ lavage (n = 27; 3 replicates, A1); imipenem/cilastatin + 0.9% NaCl lavage (n = 15; 3 replicates, A2); or imipenem/cilastatin + 0.9% NaCl + 0.25% PPi_3_/PPi_6_ lavage (n = 10; 2 replicates, A3). (H) Kaplan-Meier survival curves of mice infected IP with polymicrobial slurry and treated 20 min later with cefoxitin (100 mg/kg BW; s.c.) + 1 mL 0.9% NaCl IP with or without 0.1% PPi_3_/PPi_6_, followed 4 h later by laparotomy with 0.9% NaCl lavage (B1); imipenem/cilastatin and laparotomy with 0.9% NaCl lavage (B2); or imipenem/cilastatin and laparotomy with 0.9% NaCl supplemented with 0.25% PPi_3_/PPi_6_ lavage (B3; initial IP PPi_3_/PPi_6_ administration); n = 15 per group (3 replicates). Imipenem/cilastatin was administered at 1.5 mg/kg BW (s.c.) and cefoxitin at 100 mg/kg BW; s.c.. Statistical analysis by Kaplan-Meier log-rank (Mantel-Cox) test and log-rank test with Holm-Šídák multiple comparison adjustment ([B); [D]; [G; H]) and two-way RM-ANOVA with Tukey post hoc correction ([E]). Error bars show ± SEM ([E]). *Created in BioRender. Cira, K. (2027)* https://BioRender.com/2h2kbgr *([A, C, F])*.

Having demonstrated that PPi_3_/PPi_6_-supplemented lavage improves survival following lethal polymicrobial intra-abdominal sepsis, we next examined whether this protective effect was associated with reduced bacterial dissemination. Mice were challenged with IP with the pooled polymicrobial cecal contents containing *P. aeruginosa* P2 and *S. marcescens* followed by laparotomy alone or laparotomy with either 0.9% NaCl or 0.25% PPi_3_/PPi_6_ lavage (**Fig. 1C**). Survival differed significantly across treatment groups (*P*<0.0001; **Fig. 1D**). Mice treated with laparotomy alone exhibited the poorest outcome. Lavaging the peritoneal cavity with 0.9% NaCl to obtain source control significantly improved survival compared with laparotomy alone (*P*=0.0094). PPi_3_/PPi_6_-supplemented lavage further improved survival compared with 0.9% NaCl lavage (*P*=0.0045) and laparotomy alone (*P*<0.0001; **Fig. 1D**). PPi_3_/PPi_6_ enriched normal saline lavage also significantly reduced bacterial burden across all compartments examined, including blood (*P*=0.0196), peritoneal fluid (*P*=0.0001), liver (*P*=0.0329), and spleen (*P*=0.0007), with significant effects of both treatment (*P*=0.0013) and anatomical compartment (*P*<0.0001; **Fig. 1E**). In 0.9% NaCl-treated animals, the peritoneal cavity retained the predominant bacterial inoculum, whereas PPi_3_/PPi_6_ markedly reduced the peritoneal bacterial burden and its systemic dissemination (**Fig. 1E**).

In the clinical setting, patients with intra-abdominal sepsis typically present hours after the infection has progressed, when clinical symptoms develop ^9,10^. Treatment is initiated immediately with empirical antibiotics, followed by diagnostic evaluation, source control (usually completed surgically to simultaneously repair the visceral perforation), and then subsequently with pathogen-directed antibiotic therapy based on intraoperative microbial cultures and susceptibility testing ^10^. To recapitulate these critical aspects of clinical management, we incorporated the sequential administration of empirical followed by pathogen-directed antibiotics with a temporal delay between the onset of infection and treatment. We established two distinct treatment protocols using cefoxitin, a second-generation cephalosporin commonly used for empirical treatment of intra-abdominal infections, and imipenem/cilastatin, active against both *P. aeruginosa* P2 and *S. marcescens* (**Fig. 1F**).

We first examined an early-treatment condition in which intervention was initiated 20 min after IP polymicrobial inoculation, a time at which mice already exhibited overt clinical and morphological signs of sepsis. Mice underwent laparotomy with 0.25% PPi_3_/PPi_6_ lavage alone or received imipenem/cilastatin followed by laparotomy with either 0.9% NaCl or 0.25% PPi_3_/PPi_6_ lavage. Despite the rapidly developing septic phenotype, 36-h survival remained high and did not differ significantly among treatment groups (**Fig. 1G**). These findings indicate that even after overt signs of sepsis had developed, interventions provided at 20 min post inoculum exposure, were successful independent of the treatment chosen.

Because patients with intra-abdominal sepsis do not receive immediate treatment at the moment of contamination, but typically present hours after intra-abdominal infection has progressed and clinical symptoms have developed ^9,10^, we next delayed definitive antibiotic treatment and operative source control for 4 h to more closely recapitulate the clinical scenario. All mice received empirical antibiotic therapy with cefoxitin 20 min after IP inoculation, either alone or in combination with IP administration of normal saline or PPi_3_/PPi_6_. At 4 h, mice underwent laparotomy and lavage with 0.9% NaCl with or without additional imipenem/cilastatin treatment. The third group received imipenem/cilastatin followed by laparotomy and lavage with 0.25% PPi_3_/PPi_6_. at 4 h. Under these conditions, survival differed markedly among treatment groups (*P*=0.0015; **Fig. 1H**). Survival at 36 h was lowest (6.7%) in mice receiving empirical antibiotics followed by delayed 0.9% NaCl lavage. In this model, delayed antibiotic therapy with imipenem/cilastatin did not significantly improve survival. In contrast, incorporating PPi_3_/PPi_6_ into the treatment regimen significantly increased survival to 66.7% compared with both treatment groups (adjusted *P* = 0.0011 and *P* = 0.0478, respectively; **Fig. 1H**). These findings demonstrate that ultra-short-chain polyPs supplemented normal saline lavage can confer an additional survival benefit under treatment conditions when antibiotics plus source control with normal saline lavage fail-a more typical presentation than is currently framed with the CLP model. The protective effect of ultra-short-chain polyPs becomes particularly evident in established intra-abdominal sepsis, under treatment conditions that more closely recapitulate delayed clinical presentation with surgical source control. Consistent with previous observations ^36^, pathogen-directed antibiotic therapy initiated 4 h after IP inoculation was insufficient to prevent mortality despite the attempt at surgical source control, underscoring the additional therapeutic benefit of PPi_3_/PPi_6_ supplemented normal saline lavage.

### PPi_3_/PPi_6_-supplemented lavage shifts the antibiotic sensitivity of *P. aeruginosa* P2 and *S. marcescens*

Empirical antibiotic treatment is routinely initiated in patients with suspected intra-abdominal sepsis before the causative pathogens and their antimicrobial susceptibilities are established ^37^. The mere presence of MDR pathogens within an intra-abdominal septic collection portends a worse prognosis-a trend that is increasing in incidence ^38^. Yet, patients frequently present after infection has significantly progressed, potentially limiting the effectiveness of antibiotics ^9,10^. Given that both *P. aeruginosa* P2 and *S. marcescens* used in the polymicrobial sepsis model are MDR, we therefore examined whether the combined solution of PPi_3_/PPi_6_ could enhance the sensitivity of the antibiotics used to eliminate these pathogens. Both organisms were exposed *in vitro* to increasing concentrations of cefoxitin or imipenem/ cilastatin in the presence or absence of 0.25% PPi_3_/PPi_6_, and bacterial growth was quantified.

In *P. aeruginosa* P2, increasing concentrations of cefoxitin from 62.5 to 500 µg/mL produced little growth inhibition, consistent with the limited susceptibility of this strain to cefoxitin^39^. In contrast, the addition of 0.25% PPi_3_/PPi_6_ markedly reduced growth at every cefoxitin concentration tested (FDR-adjusted *q*<0.0001; **Fig. 2A**) in a dose-dependent manner (**Supplementary Table 1**). Imipenem/cilastatin alone (0.05 to 0.125 µg/mL) had little effect on *P. aeruginosa* P2 growth, whereas the addition of 0.25% PPi_3_/PPi_6_ suppressed growth at all antibiotic concentrations tested in a dose-dependent manner (**Fig. 2B**; **Supplementary Table 1**). This effect was not restricted to *P. aeruginosa* P2. In MDR *S. marcescens*, cefoxitin (125 and 250 µg/mL) alone resulted in only a modest reduction in growth, whereas addition of 0.25% PPi_3_/PPi_6_ markedly suppressed growth at both concentrations in a dose-dependent manner (**Fig. 2C; Supplementary Table 1**). Similarly, at 0.125 µg/mL imipenem/cilastatin, the addition of PPi_3_/PPi_6_ reduced OD_600_ from 0.7859 to 0.1029 (*P*=0.0010; **Fig. 2D**). These findings demonstrate that PPi_3_/PPi_6_ potentiates antibiotic-mediated growth suppression in both MDR pathogens, particularly when antibiotics alone exhibit limited efficacy. The underlying mechanism remains to be elucidated.

**Figure 2.**
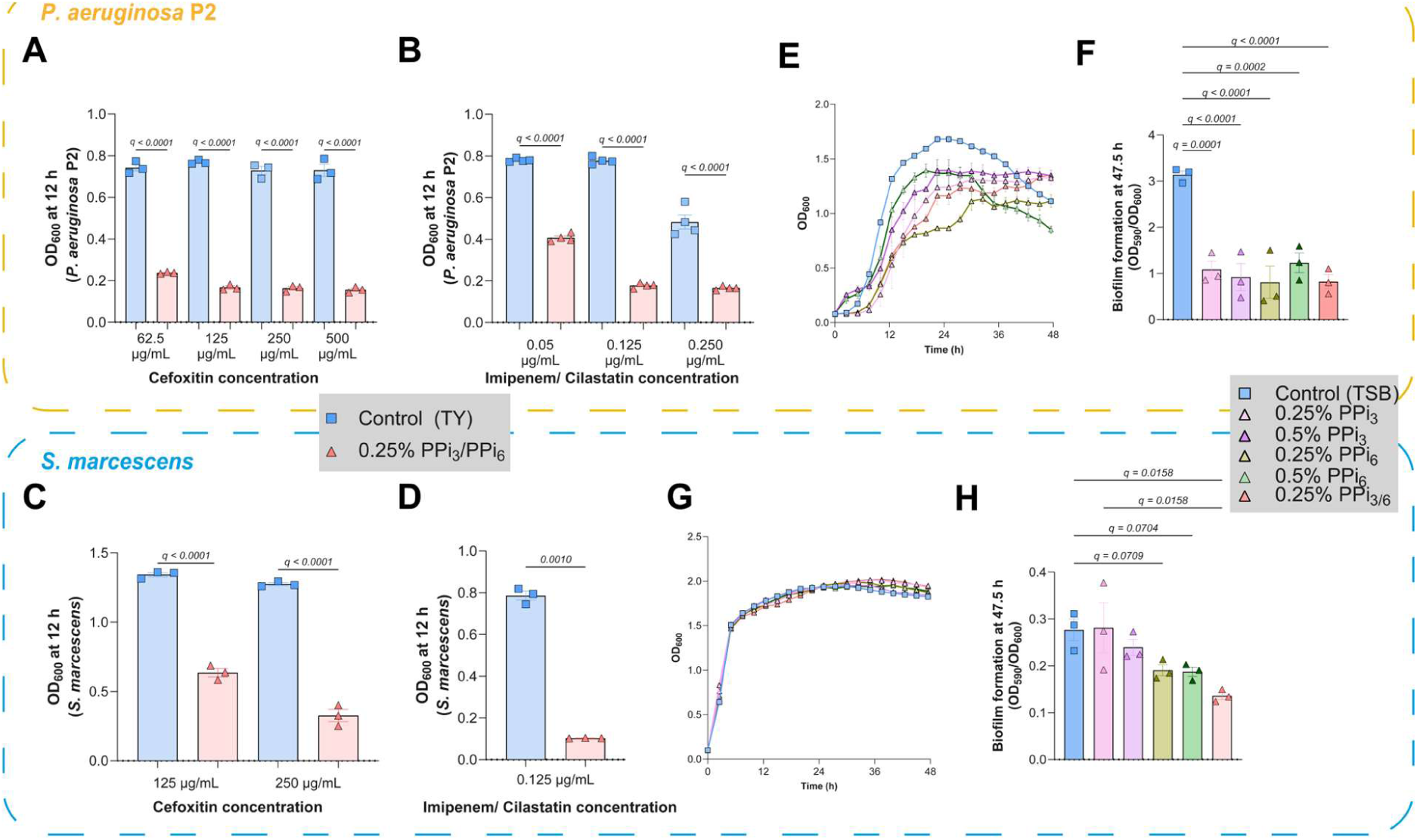
Ultra-short-chain PPi_3_/PPi_6_ shifts the sensitivity of antibiotics to MDR *P. aeruginosa* P2 and *S marcescens and* inhibits biofilm formation independent of growth. (**A)** Growth (OD_600_) of *P. aeruginosa* P2 over 12h with increasing concentrations of cefoxitin (62.5–500 µg/mL) or **(B)** imipenem/cilastatin (0.05–0.25 µg/mL) in TY ± 0.25% PPi_3_/PPi_6_. **(C)** Growth (OD_600_) of *S. marcescens* over 12h with increasing concentrations of cefoxitin (125 or 250 µg/mL) or **(D)** with imipenem/cilastatin (0.125 µg/mL)in TY ± 0.25% PPi_3_/PPi_6_; 3 biologic replicates per group, each assessed in 3 technical replicates (A-D). **(E)** Planktonic growth (OD_600_) of *P. aeruginosa* P2 over 47.5 h and **(F)** Biofilm formation (OD_590_ and normalized to OD_600_) at 47.5h in TSB ± PPi_3_ (0.25%, 0.5%), PPi_6_ (0.25%, 0.5%), or 0.25% PPi_3_/PPi_6_. **(G)** Planktonic growth (OD_600_) of *S. marcescens* over 47.5 h and **(H)** Biofilm formation (OD_590_ and normalized to OD_600_) at 47.5h in TSB ± PPi_3_ (0.25%, 0.5%), PPi_6_ (0.25%, 0.5%), or 0.25% PPi_3_/PPi_6_. n = 3 biologic replicates per group, each assessed in 4 technical replicates (E-H). Statistical analysis by ordinary one-way ANOVA with Benjamini-Krieger-Yekutieli correction ([A-C], [E], [G]), Welch’s unpaired t-test ([D]), and two-way RM ANOVA with Benjamini-Krieger-Yekutieli correction ([F], [H]). Error bars show ± SEM ([A-H]).

### PPi_3_ and PPi_6_ suppress the virulence of MDR *P. aeruginosa* P2 and *S marcescens* independent of bacterial growth

We compared the individual and combined effects of PPi_6_ versus PPi_3_ on the virulence of *P. aeruginosa* P2 and *S. marcescens* as these ultra-short-chain lengths have been shown by others to have unique biological effects ^40^. Each polyP compound was evaluated individually at 0.25% and 0.5% to directly compare their intrinsic antibacterial activity. The growth of *P. aeruginosa* P2 was modestly, yet significantly affected by both PPi_3_ and PPi_6_ treatment in a concentration and time-dependent manner (*P*=0.0166, *P*=0.0013). Lower mean OD_600_ values relative to TSB controls emerged during the mid-log phase and persisted into early stationary phase, most consistently with 0.5% PPi_3_ and 0.5% PPi_6_ (FDR-adjusted *q*<0.05). At a matched total polyP concentration of 0.5%, the combined formulation (0.25% PPi_3_/PPi_6_) produced weaker and more transient growth suppression than either 0.5% single-agent treatment, comparable to the effects of the 0.25% single-agent treatments (FDR-adjusted *q* < 0.05 at selected mid-log to early stationary phase time points). Growth differences were no longer significant in late stationary phase across all treatment conditions (**Fig. 2E; Supplementary Fig. 1A**). All polyP treatments significantly reduced growth-normalized biofilm formation in *P. aeruginosa* P2 at 47.5 h in a dose-independent manner (*P* < 0.0001) (FDR-adjusted *q* ≤ 0.0002 for all comparisons vs. TSB; **Fig. 2F**). Consistent with this growth-independent effect, multivariable least-squares regression of biofilm production (OD_590_) at 47.5 h showed that OD_600_ was not a significant predictor, whereas treatment remained highly significant (*P*=0.00006, *R*^2^=0.891), supporting a growth-independent anti-biofilm effect (**Supplementary Fig. 1B**).

Similar to *P. aeruginosa* P2, we next examined the effects of polyP treatment on *S. marcescens. S. marcescens* growth was modestly affected by polyP treatment over time (*P*=0.0471, *P*< 0.0001). Both PPi_3_ and PPi_6_ produced only limited and transient deviations from TSB controls. At matched total polyP concentrations, the combined formulation (0.25% PPi_3_/PPi_6_) produced the most consistent alteration in growth dynamics, from late exponential through late stationary phase (FDR-adjusted *q*<0.05; **Fig. G, Supplementary Fig. 1C**). Growth-normalized biofilm formation by *S. marcescens*, however, differed significantly among treatments (*P*=0.0114). Only the combined formulation significantly reduced biofilm formation relative to TSB (FDR-adjusted *q*=0.0158), whereas 0.25% and 0.5% PPi_6_ each showed a non-significant trends toward reduced biofilm formation (FDR-adjusted *q*=0.0709 and *q*=0.0704; **Fig. 2H**). Consistent with a growth-independent effect, multivariable least-squares regression of biofilm production (OD_59_0) at 47.5 h showed that OD_600_ was not a significant predictor (*P*=0.277), whereas treatment remained significant (*P*=0.015, *R*²=0.682). After adjustment for growth, both 0.25% and 0.5% PPi_6_ independently reduced biofilm formation (*P*=0.035), whereas PPi_3_ had no effect, and the combined formulation produced the strongest suppression (*P*=0.011) (**Supplementary Fig. 1D**).

### Macrophages are required for PPi_3_/PPi_6_-mediated protection against lethal polymicrobial intra-abdominal sepsis

The reduction in peritoneal bacterial burden and systemic dissemination following PPi_3_/PPi_6_-supplemented lavage (**Fig. 1 E**) raised the question of whether local host defense mechanisms contributed to the observed protection. Given the central role of peritoneal macrophages in the recognition, uptake, and clearance of gram-negative bacteria ^41,42^, we next determined whether macrophages are required for PPi_3_/PPi_6_-mediated survival effect observed in this model.

To test this, mice were depleted of peritoneal macrophages by IP administration of liposomal clodronate 48 h before challenge with the polymicrobial cecal slurry containing *P. aeruginosa* P2 and *S. marcescens*. Following infection, macrophage-intact mice underwent laparotomy and peritoneal lavage with either 0.9% NaCl or 0.25% PPi_3_/PPi_6_-supplemented 0.9% NaCl, whereas macrophage-depleted mice received 0.25% PPi_3_/PPi_6_-supplemented saline lavage (**Fig. 3A**). Survival differed significantly among groups (*P*=0.0234; **Fig. 3B**). In macrophage-depleted animals, PPi_3_/PPi_6_-supplemented lavage was associated with earlier mortality compared with macrophage-intact animals receiving the same treatment (*P*=0.0433). In contrast, PPi_3_/PPi_6_ significantly improved survival in macrophage-intact mice compared with 0.9% NaCl lavage (*P*=0.0214) (**Fig. 3B**). Taken together, these findings support a macrophage-dependent component of the PPi_3_/PPi_6_-mediated protection in this model of lethal polymicrobial intra-abdominal sepsis.

**Figure 3.**
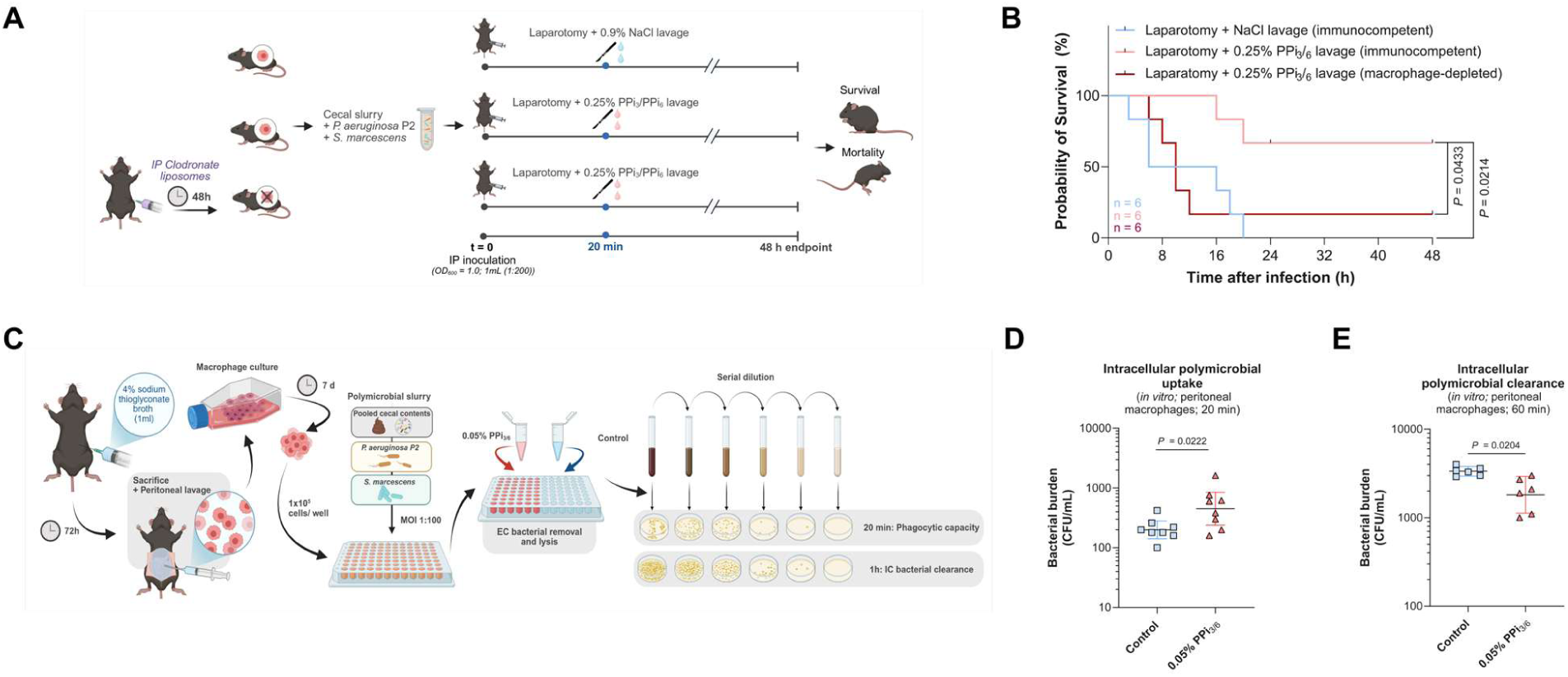
Macrophages are required for the PPi_3_/PPi_6_-mediated survival benefit against lethal polymicrobial intra-abdominal sepsis in mice. **(A)** Schematic overview of the macrophage-depletion model. **(B)** Kaplan-Meier survival curves of control or macrophage-depleted mice following IP inoculation with polymicrobial slurry, and laparotomy with lavage using either 0.9% NaCl or 0.9% NaCl+0.5% PPi_3_/PPi_6_ (n=6/group; 2 replicates) **(C)** Schematic overview of the *in-vitro* macrophage uptake and clearance assay. **(D)** Intracellular polymicrobial bacterial burden in peritoneal macrophages at 20 min (early uptake phase) in the presence or absence of 0.05% PPi_3_/PPi_6_. CFU were quantified and plotted as CFU/mL on a logarithmic scale (n = 8 biological replicates). **(E)** Intracellular polymicrobial bacterial burden in peritoneal macrophages at 60 min in the presence or absence of 0.05% PPi_3_/PPi_6_. CFU were quantified and plotted as CFU/mL on a logarithmic scale (n = 6 biological replicates). Statistical analysis by Kaplan-Meier log-rank (Mantel-Cox) test and log-rank test with Holm-Šídák multiple comparison adjustment ([B]), two-way RM-ANOVA with Tukey post hoc correction ([C]), and two-tailed unpaired Welch’s t-test on log_10_-transformed CFU values ([D; E]). Error bars show geometric mean with 95% confidence intervals ([D; E]). *Created in BioRender. Cira, K. (2027)* https://BioRender.com/2h2kbgr ([A], [C])

The reduced survival of macrophage-depleted mice despite PPi_3_/PPi_6_-supplemented lavage suggested that macrophages participate in the host response associated with ultra-short-chain polyP-mediated protection. We next examined the degree to which PPi_3_/PPi_6_ might alter macrophage handling (microbiocidal and phagocytic function) of the polymicrobial inoculum used in this model. Thioglycolate-elicited peritoneal macrophages were exposed *in vitro* to the polymicrobial inoculum, containing *P. aeruginosa* P2 and *S. marcescens*, at a multiplicity of infection of 1:100 in the presence or absence of 0.05% PPi_3_/PPi_6_. This design reproduced the microbial composition and combined PPi_3_/PPi_6_ treatment used in the initial polymicrobial sepsis model, while the lower PPi_3_/PPi_6_ concentration was selected to approximate the reduced exposure expected at the immune-pathogen interface following dilution and removal of the lavage solution *in vivo*. Following removal of extracellular bacteria using gentamicin, intracellular bacterial burden was quantified by CFU enumeration to assess early bacterial uptake at 20 min and subsequent intracellular bacterial persistence at 60 min (**Fig. 3C**). At 20 min, macrophages exposed to 0.05% PPi_3_/PPi_6_. contained significantly more intracellular bacteria than vehicle-treated controls (*P*=0.0222; **Fig. 3D**), consistent with increased early bacterial uptake. By 60 min, however, intracellular bacterial burden was significantly lower in PPi_3_/PPi_6_-treated macrophages than in controls (*P*=0.0204; **Fig. 3E**), consistent with enhanced intracellular bacterial clearance.

Together, these findings support a macrophage-dependent component of PPi_3_/PPi_6_-mediated protection, with enhanced bacterial uptake and intracellular clearance potentially contributing to the reduced bacterial dissemination and improved survival in this model.

### Low-molecular-weight human platelet-derived polyphosphate recapitulates the activity of ultra-short-chain polyphosphates *in vitro*

Having established that ultra-short-chain polyphosphates alter bacterial behavior, macrophage responsiveness to the polymicrobial inoculum and pathogen sensitivities to antibiotics, we next asked whether human platelet-derived material exhibits comparable biological activity *in vitro*. Human platelets represent a major endogenous reservoir of polyphosphates which are released during physiologic stress, including surgery, infection, and critical illness ^43^. Platelet-derived polyphosphates are generally shorter than the long-chain polymers found in many microorganisms, and previous studies have demonstrated that polyphosphate chain length is an important determinant of biological function ^43^. We therefore sought to determine whether the biological activity of human platelet-derived polyphosphates preferentially segregates with lower- or higher-molecular-weight fractions. Demonstrating a beneficial effect of human platelet-derived activity with lower-molecular-weight fractions would provide scientific plausibility to pursue further clinical studies.

We next isolated polyphosphate-containing material from human platelets and examined whether platelet-derived fractions reproduced the effects previously observed with defined ultra-short-chain PPi_3_/PPi_6_ preparations. Material was extracted from lysed human platelets and separated into cell-free soluble fractions, including an unfractionated extract, a <3-kDa ultrafiltrate enriched for lower-molecular-weight species, and a ≥3-kDa retentate containing larger molecular species (**Fig. 4A**). To assess the presence of enzymatically hydrolysable phosphate-containing material, inorganic phosphate was quantified before and after alkaline phosphatase (ALP) digestion. ALP digestion markedly increased detectable phosphate across all tested extract concentrations (*P*<0.0001), whereas neither extract concentration nor the concentration-by-digestion interaction was significant. Significant increases were observed at 25 ng/µL (adjusted *P*=0.0084), 50 ng/µL (adjusted *P*=0.0014), and 100 ng/µL (adjusted *P*=0.0078), consistent with the presence of phosphatase-sensitive phosphate-containing compounds (**Fig. 4B**).

**Figure 4.**
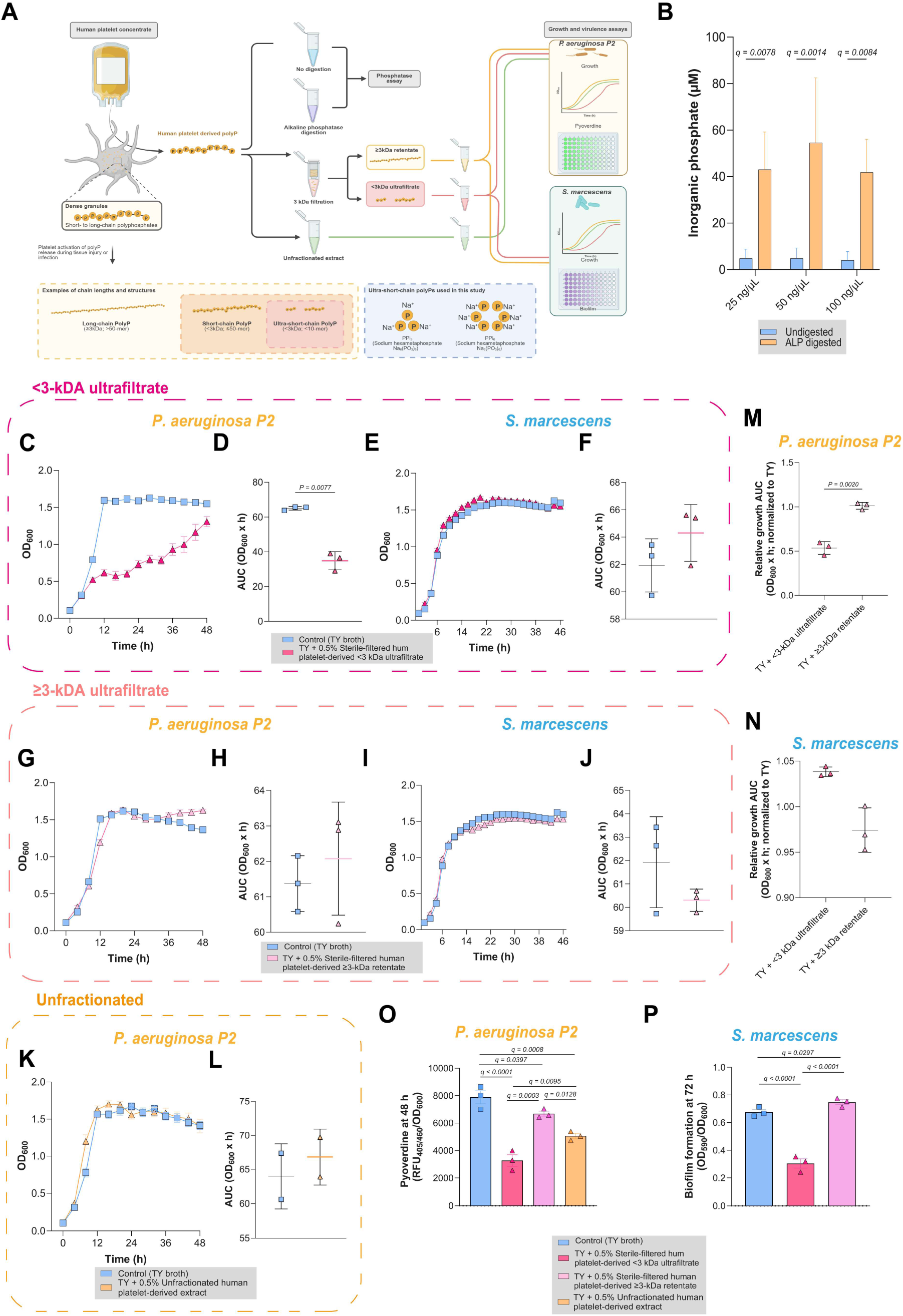
Low-molecular-weight human platelet-derived polyphosphate recapitulates the growth-modulating and growth-independent anti-virulence activity of ultra-short-chain polyphosphates. **(A)** Schematic overview of human platelet-derived polyP extraction, fractionation, and functional characterization. **(B)** Inorganic phosphate concentrations in human platelet-derived polyphosphate-containing extracts at 25, 50, and 100 ng/µL before and after ALP digestion, quantified using a Malachite Green assay; **(C)** Planktonic growth of *P. aeruginosa* P2 over 48 h in TY broth ± 0.5% sterile-filtered human platelet-derived <3-kDa ultrafiltrate and **(D)** cumulative growth quantified by AUC. **(E)** Planktonic growth of *S. marcescens* over 46 h in TY broth ± 0.5% sterile-filtered human platelet-derived <3-kDa ultrafiltrate and **(F)** cumulative growth quantified by AUC. **(G)** Planktonic growth of *P. aeruginosa* P2 over 48 h in TY broth ± 0.5% sterile-filtered human platelet-derived ≥3-kDa retentate and **(H)** cumulative growth quantified by AUC. **(I)** Planktonic growth of *S. marcescens* over 46 h in TY broth ± 0.5% sterile-filtered human platelet-derived ≥3-kDa retentate and **(J)** cumulative growth quantified by AUC. **(K)** Planktonic growth of *P. aeruginosa* P2 over 48 h in TY broth ± 0.5% sterile-filtered unfractionated human platelet-derived extract and **(L)** cumulative growth quantified by AUC. **(M)** Direct comparison of cumulative growth of *P. aeruginosa* P2 and **(N)** exposed to the <3-kDa ultrafiltrate or ≥3-kDa retentate. AUC values were normalized to the respective matched TY control and are expressed as relative growth (treatment/TY). **(O)** Growth-normalized pyoverdine production of *P. aeruginosa* P2 after 48 h in TY broth ± 0.5% sterile-filtered human platelet-derived <3-kDa ultrafiltrate, ≥3-kDa retentate, or unfractionated extract, expressed as RFU_405/460_ normalized to OD_600_. **(P)** Growth-normalized biofilm formation (OD_590_ normalized to OD_600_) of *S. marcescens* after 72 h in TY broth ± 0.5% sterile-filtered human platelet-derived <3-kDa ultrafiltrate or ≥3-kDa retentate, quantified by crystal violet staining. (B-J; M, N, O) n = 3 biologic replicates per group, each assessed in 3 technical replicates; (K,L) n = 2 biologic replicates per group, each assessed in 2 technical replicates, Statistical analysis by two-way ANOVA with Šídák multiple-comparison correction ([B]); Welch’s unpaired t-test for AUC comparisons ([[D], [F], [H], [J], [L-N]); and ordinary one-way ANOVA with Benjamini-Krieger-Yekutieli correction ([F]). Error bars show ± SD ([A], [E], [F]), and ordinary one-way ANOVA with Benjamini–Krieger–Yekutieli correction ([O], [P]). Data are presented as mean ± SEM ([C], [E], [G], [I], [K]) and mean ± SD ([B], [D], [F], [H], [J], [L-P]). *Created in BioRender. Cira, K. (2027)* https://BioRender.com/2h2kbgr ([A])

Having established the presence of phosphatase-sensitive material, we next tested whether bacterial growth-modulating activity segregated according to molecular weight, *P. aeruginosa* P2 was grown in TY broth alone or in the presence of 0.5% of each platelet-derived fraction. Growth kinetics differed significantly in the presence of the <3-kDa ultrafiltrate, with significant effects of treatment (*P*=0.0007), time (*P*<0.0001), and treatment-by-time interaction (*P*=0.0004). Lower OD_600_ values relative to TY controls emerged during late exponential growth and persisted into stationary phase from 8 h through 40 h (FDR-adjusted *q* = 0.0002–0.0470). Differences were no longer significant at 44 h or 48 h (both *q* > 0.05; **Fig. 4C, Supplementary Fig. 2A**). The 48-h AUC was significantly reduced (*P* = 0.0077; Fig. 4D). Thus, the <3-kDa platelet-derived fraction produced a sustained alteration in *P. aeruginosa* P2 growth dynamics from late exponential through stationary phase, while bacterial density converged with control cultures during late stationary phase.

We next examined whether the same fraction affected the second MDR pathogen used in our polymicrobial infection model, *S. marcescens*. In contrast to *P. aeruginosa* P2, exposure to the <3-kDa ultrafiltrate did not significantly alter *S. marcescens* growth at any measured time point (**Fig. 4E; Supplementary Fig. 2B**). The growth curves remained closely aligned throughout the observation period, and cumulative bacterial growth, assessed by AUC, did not differ significantly from TY controls (**Fig. 4F**). These findings indicate that the growth-suppressive activity of the <3-kDa platelet-derived fraction observed in *P. aeruginosa* P2 was not reproduced in *S. marcescens*.

We then examined the effects of the higher-molecular-weight platelet-derived fraction. In *P. aeruginosa* P2, the ≥3-kDa retentate did not significantly affect growth kinetics or AUC (**Fig. 4G, H; Supplementary Fig. 2C**). Similarly, *S. marcescens* growth remained largely unaffected by the ≥3-kDa retentate. Apart from a significant difference at the initial measurement (*q*=0.0071, **Fig. 4I, Supplementary Fig. 2D**), neither subsequent growth kinetics nor AUC differed significantly from TY controls (**Fig. 4 J**). The unfractionated extract likewise did not significantly alter *P. aeruginosa* P2 growth kinetics or cumulative growth (**Fig. 4K, L; Supplementary Fig. 2E**). To directly compare the growth-modulating activity of the lower- and higher-molecular-weight platelet-derived fractions, we compared their control-normalized AUC values. In *P. aeruginosa* P2, the <3-kDa ultrafiltrate produced a significantly greater reduction in cumulative bacterial growth than the ≥3-kDa retentate (*P*=0.0020; **Fig. 4M**). In contrast no significant difference between fractions was observed in *S. marcescens* (**Fig. 4N**). These results indicate that growth-modulating activity preferentially segregated with the <3-kDa platelet-derived fraction in *P. aeruginosa* P2, whereas neither fraction produced a sustained growth-suppressive effect in *S. marcescens*.

We next determined whether platelet-derived fractions influenced bacterial virulence-associated phenotypes independent of their effects on planktonic growth. In *P. aeruginosa* P2, growth-normalized pyoverdine production, a quorum sensing dependent virulence phenotype, was significantly reduced at 48 h by the <3-kDa fraction (FDR-adjusted *q*<0.0001), the unfractionated extract (*q*=0.0008), and, to a lesser extent, the ≥3-kDa retentate (*q*=0.0397). Suppression was significantly greater with the <3-kDa fraction than with other preparations (FDR-adjusted *q*=0.0003-0.0095; **Fig. 4O**). These results indicate that the <3-kDa platelet-derived fraction preferentially suppresses a growth-normalized virulence-associated phenotype in *P. aeruginosa*P2, consistent with the anti-virulence activity observed following exposure to defined ultra-short-chain polyphosphates. Given the absence of significant growth suppression in *S. marcescens*, we next determined whether the platelet-derived fractions altered biofilm formation, an additional quorum sensing dependent phenotype particular to this organism. Despite the comparable planktonic growth observed across treatment groups, the <3-kDa ultrafiltrate markedly reduced growth-normalized biofilm formation compared with TY controls (FDR-adjusted *q* < 0.0001) and the ≥3-kDa retentate (*q* < 0.0001). Interestingly, the ≥3-kDa retentate significantly increased biofilm formation relative to TY controls (*q* = 0.0297; **Fig. 4P**). Thus, the two platelet-derived fractions exerted divergent effects on *S. marcescens* biofilm formation despite having no sustained effect on planktonic growth. Together, these findings demonstrate that the biological activity of human platelet-derived fractions differs according to molecular weight and bacterial species as others have suggested ^44^. The lower-molecular-weight fraction preferentially reproduced the growth-modulating and anti-virulence activities of defined ultra-short-chain polyphosphates.

### Ultra-short-chain polyPs exhibit a favorable preclinical safety profile as peritoneal lavage agents when added to normal saline

In order for the clinical application of PPi_3_/PPi_6_’s added to normal saline to be used as abdominal lavage agents, it is important to establish that its use does not induce cytotoxicity in normal and non-malignant cells, does not promote tumor growth, does not increase the risk of bleeding or cause hyperphosphatemia. This is especially important given that wound and cavity irrigations are common following all procedures including those that are elective and not considered visibly infected ^45,46^. Furthermore, given the established role of polyPs in the regulation of coagulation ^47,48^, their local administration at therapeutic concentrations warrants evaluation of both systemic and intra-abdominal hemostasis.

We first examined the effects of increasing concentrations of combined PPi_3_/PPi_6_ on representative non-malignant epithelial, stromal, and innate immune cells. After 4 h of exposure, murine intestinal epithelial cells exhibited a modest reduction in viability at higher concentrations (*P* = 0.0011 and *P* = 0.0016; **Fig. 5A**), whereas NIH/3T3 fibroblasts and primary peritoneal macrophages exhibited a concentration-dependent reduction in viability (**Fig. 5B,C**). Notably, viability at the therapeutic lavage concentration of 0.25% PPi_3_/PPi_6_ remained largely preserved across all three cell types.

**Figure 5.**
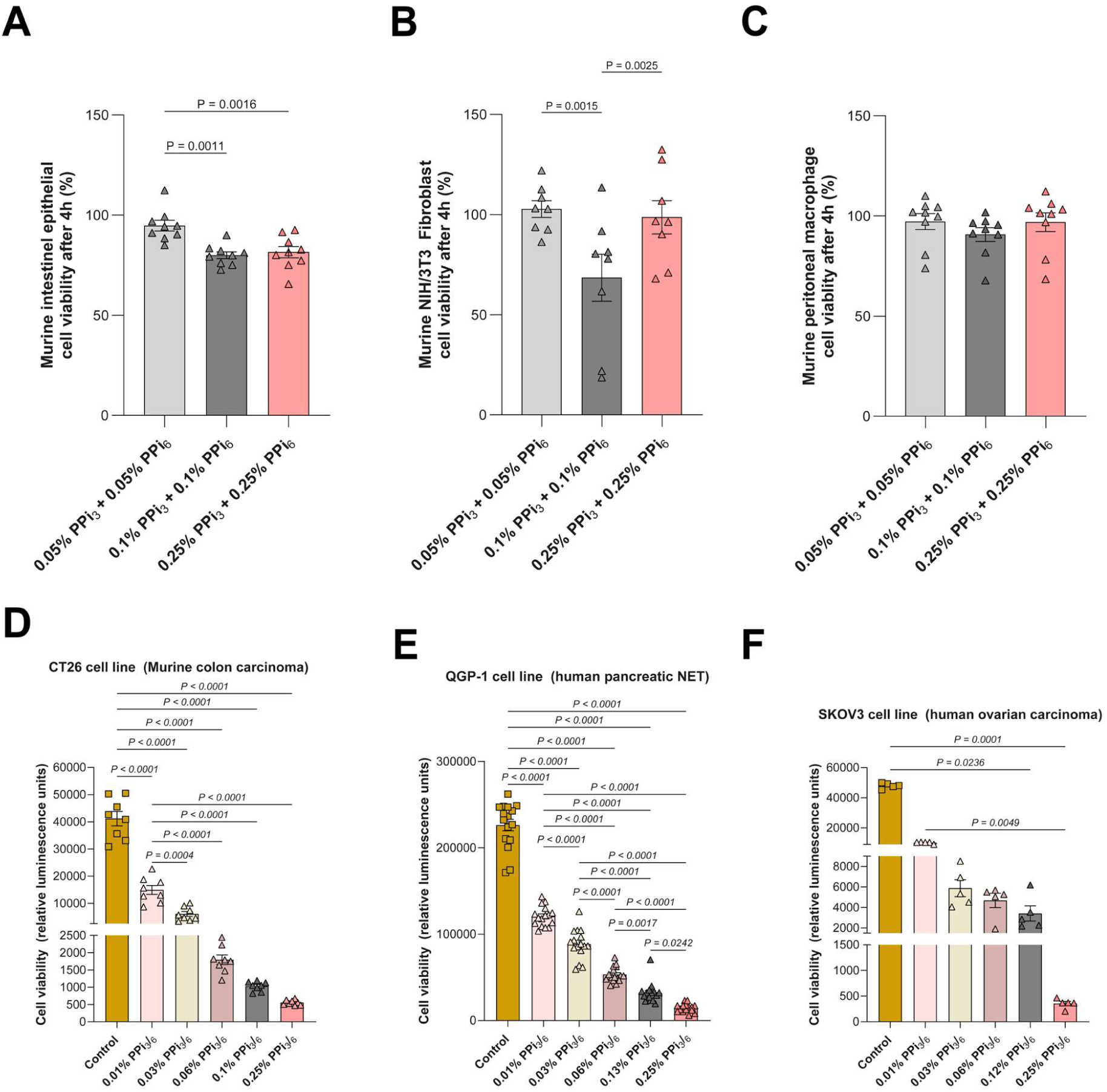
Ultra-short-chain polyPs largely preserve non-malignant cell viability and reduce tumor cell viability *in vitro*. **(A-C)** Cell viability of murine intestinal epithelial cells (**A**; n = 9, pooled from 2 replicates), NIH/3T3 fibroblasts (**B**; n = 8, pooled from 2 replicates), and primary peritoneal macrophages (**C**; n = 9, pooled from 2 replicates) following 4 h exposure to increasing concentrations of combined PPi_3_/PPi_6_ (0.05, 0.1%, and 0.25). Cell viability was quantified using a CCK-8 assay and expressed as a percentage of control. **(D-F)** Cell viability of CT26 murine colon carcinoma cells (**D**; n = 8/group, pooled from 2 replicates), QGP-1 human pancreatic neuroendocrine tumor cells (**E**; n = 16/group, pooled from 2 replicates), and SKOV3ip human ovarian carcinoma cells (**F**; n = 5/group) following 16 h exposure to culture media with or without increasing concentrations of combined PPi3/PPi6 (0.01-0.25%), measured as relative luminescence units. Statistical analysis by ordinary one-way ANOVA with Benjamini-Krieger-Yekutieli correction ([A-C]), one-way ANOVA with Tukey’s post-hoc test ([D], [E]), Kruskal-Wallis test with Dunn’s post-hoc correction ([F]). Error bars show ± SEM ([A-F]).

We next evaluated whether PPi_3_/PPi_6_ exposure affected tumor cell viability in malignancies commonly encountered during abdominal surgery. In contrast to non-malignant cells, 16 h of PPi_3_/PPi_6_ exposure reduced viability in a concentration-dependent manner in murine colon carcinoma (CT26), human pancreatic neuroendocrine tumor (QGP-1), and human ovarian carcinoma (SKOV3ip) cells (all *P* < 0.0001 versus control for CT26 and QGP-1; *P* = 0.0236 at 0.12% and *P* = 0.0001 at 0.25% for SKOV3ip; **Fig. 5D-F**).

Given the involvement of polyPs in coagulation ^47,48^, we next determined whether PPi_3_/PPi_6_-supplemented normal saline lavage affected systemic or local hemostasis following polymicrobial intra-abdominal infection ^49,50^. Mice underwent laparotomy and peritoneal lavage with either 0.9% NaCl or 0.25% PPi_3_/PPi_6_, followed by assessment of tail-tip bleeding time and hemolysis (**Supplementary Fig. 3A**). Neither bleeding time nor hemolysis differed significantly between treatment groups (**Supplementary Fig. 3B,C**). To evaluate serum phosphate levels following peritoneal administration of PPi_3_/PPi_6,_ phosphate-associated fluorescence was monitored over 5 h. No significant differences were detected between treatment groups following adjustment for multiple comparisons (**Supplementary Fig. 3D**). Finally, to assess surgical hemostasis at the operative site we performed a partial hepatectomy in polymicrobial slurry-challenged mice ^51^. Mice underwent an approximately 30% left-lobe hepatectomy followed by lavage with 0.9% NaCl or PPi_3_/PPi_6_-supplemented saline (**Supplementary Fig. 3E**). Resected liver mass and time to complete hepatic hemostasis were comparable between groups (**Supplementary Fig. 3F,G**), indicating that PPi_3_/PPi_6_ lavage did not measurably prolong bleeding from the hepatic resection surface.

Collectively, these findings support a favorable preliminary safety profile of PPi_3_/PPi_6_-supplemented peritoneal lavage without detectable adverse effects on systemic or local hemostasis or serum phosphate levels under the tested experimental conditions.

## DISCUSSION

Traditionally, host-directed druggable targets have dominated the field of sepsis research based on the prevailing notion that sepsis is considered to be life-threatening organ dysfunction caused by a dysregulated host response, as defined by the society of critical care medicine ^52^. Perhaps the term “caused” has confused this field by suggesting that causality between a dysfunctional host cell response and organ failure/mortality has been established. Yet whether the host response is a cause or consequence of the ongoing organ failure and mortality in humans remains to be determined^53^, although in mice subjected to CLP or LPS this appears to be the case ^54^. While it is assumed that sepsis occurs in response to an infection, the very pathogens that may have initiated the response seem to fade into the background as investigators and practioners assume that their virulence (i.e., ability to induce harmfulness/organ failure/mortality) has been eliminated by antibiotics and/or source control ^55^. While there is little doubt that host targets (immunity/inflammation) are involved in the sepsis response leading to mortality, whether they can be adequately informed by the CLP or LPS injection models is debatable; yet they continue to be reported ^14,56^. Here we suggest that virulence, associated with clinical infection, organ failure or mortality, should be framed as neither a property of the pathogen nor that of the host, but rather a property of their interaction. Targeting the “interactome” may be a more reasonable approach to understand how to intervene in human sepsis and how it is modeled may be critically important. For this reason, we rationalized that ultra-short-chain polyPs may be of benefit to human sepsis given that platelets are known to release polyPs of various chain lengths during catabolic stress and the chain length that eventually ends up in sites of tissue damage, e.g. surgical injury or infection, is largely determined by enzymatic degradation of both bacterial and host phosphatases ^57,58^. Although some have determined that polyPs in injured wounds may be at chain lengths of 60-100, the actual length of polyPs in contaminated wounds is unknown ^59^.

The ability of polyPs to prevent or treat the lethality of infection is dependent on the chain length of the polymer, the animal model used, the timing and route of administration of the infectious agent and the antibiotics used ^60,40^. In general short chain polyPs (60-100) are considered to be proinflammatory and procoagulant whereas long chain polyPs (>200) are considered immunosuppressive ^60^. For example, in one report, IP long chain polyphosphates (∼700-mer length) were demonstrated to impair immune clearance mechanisms leading to increased mortality in a mouse model involving IP inoculation by *E. coli* ^61^. On the other hand, protection against lethality was observed in a sepsis model using intravenous injection of LPS. In this latter model, a chain length of ∼150 of intravenous polyphosphate was administered before and 1 hour after LPS administration and observed to be protective against mortality ^62^. PolyPs can also influence the healing of wounded tissues when very short length polyPs (<30-mers) are used ^58^. Here we argue that the scientific plausibility of ultra-short length polyPs (a 3-mer and a-6 mer) as additives to normal saline with which to irrigate infected tissues can only be tested in animal models that more closely recapitulate the presentation and treatment of septic patients ^10^. While others have proposed that certain polyPs may benefit infection-related complications by regulating multiple elements within the host-pathogen interface (i.e., the interactome), here we propose that, to date, the chain lengths used and the models employed, have limitations ^60^.

PolyPs are linear polymers of phosphate units that are evolutionary conserved across all domains of life ^60,63^. In bacteria, polyPs are synthesized by polyphosphate kinases (*ppk’s*) and function as central regulators of stress adaptation, metabolism, and virulence ^64–66^. Therefore, phosphate availability, known to be scarce in physiologically stressed tissues ^67^, can trigger microbial virulence expression forcing bacteria to express a proinflammatory phenotype in an otherwise sterile environment ^68–70^.

To our knowledge, this is the first report to demonstrate that ultra-short chain polyPs (PPi_3_ and PPi_6_) can be used as additives to normal saline when lavaging an infected tissue space such as the peritoneum. While the precise mechanisms remain to be discovered, some type of molecular diplomacy may be operative in the “interactome” between pathogen and host. Lavaging the peritoneum; or for that matter any tissue space, with normal saline containing ultra-short-chain polyPs appears to be not only safe *in vivo* (**Supplementary Fig. 3**), but also may have some clinical merit. Although other reports consider short chain polyPs to be around 45-70 in length, here we use ultra-short-chain polymers to combat infection-related mortality ^71–73^. We have previously shown that these ultra-short-chain polyP polymers (i.e. PPi_6_) can prevent anastomotic leak in mice in association with reduced biofilm production, swimming and swarming motility in both *S. marcescens* and *P. aeruginosa* while supporting their growth ^74^. We also previously demonstrated that the normal cecal flora can enhance the virulence of *P. aeruginosa* ^24^ in a lethal peritonitis model. Yet, precisely how ultra-short-chain polyPs influence the bioenergetics of bacterial cells so that they are more susceptible to antibiotics, suppress bacterial virulence without affecting growth and activate macrophages in a beneficial way, will require further study ^73^. Further studies are needed to elucidate the exact molecular mechanisms underlying the protective effects of ultra-short-chain polyPs. Nevertheless, their incorporation into standard peritoneal lavage solutions may represent a promising complementary approach to infection control, particularly given the limitations of conventional antimicrobial strategies that rely primarily on bacterial killing ^5,75–77^.

Incorporating standard and reserve antibiotics and MDR pathogens in mouse models of sepsis is a critical step in solving the puzzle of human sepsis given that invariably patients are colonized by highly virulent and resistant organisms and empirical antibiotics are administered even when sepsis is only suspected ^37^. In addition, the mere presence of drug-resistant pathogens within an intra-abdominal infection collection portends a worse prognosis-a trend that is increasing in incidence ^38^. Yet patients often present hours to days after the onset of intra-abdominal infection and therefore even when antibiotics are administered, their administration occurs hours to days following the onset of symptoms. For example, when mice are administered the appropriate pathogen-directed antibiotics (i.e., imipenem/cilastatin) with 20 minutes in this polymicrobial infection model, mortality is dramatically improved (**Fig. 1G**). However, when mice are administered the appropriate pathogen-directed antibiotic 4 h following IP inoculation, they alone are ineffective at preventing mortality (**Fig. 1H**), as others have observed ^36^. Yet when combined with source control involving laparotomy and lavage with normal saline containing PPi_3_/_6_, mortality is prevented (**Fig. 1G**). *In vitro* data indicate that the combined solution of PPi_3_/_6_ enhances the efficacy of standard antibiotics such as cefoxitin and imipenem/cilastatin (**Fig. 2A-D**), antibiotics often used to treat intra-abdominal sepsis prior to achieving source control. It is therefore noteworthy that high variability in outcome can be observed depending on the quality and quantity of the infecting inoculum, the timing of antibiotic administration and when definitive care (i.e. source control, surgery, etc.) is provided.

## LIMITATIONS OF THE STUDY

There are several limitations to this study. Not all forms (i.e., sizes) and combinations of naturally occurring polyphosphates could be tested in this model and therefore whether this finding is specific to the 3-mer or 6-mer will require additional studies. In addition, no readouts of the bioenergetics of bacterial or immune cells are presented. Finally, although the effect of polyP (chain length 75) is known to reduce cancer cell proliferation and metastasis, further exploration of the mechanisms herein described is necessary ^78,79^. For example, we did not determine the precise mechanism by which the 3-mer and 6-mer may alter cancer cell viability. Lastly, although promising, whether the applicability of this approach can be used clinically and is generalizability across all pathogens of human interest will require formal testing of its safety and efficacy in clinical trials ^80–83^.

## MATERIALS AND METHODS

### Study design

This study tested whether ultra-short-chain length PolyPs, (i.e., PPi_3/6_) suppress bacterial virulence and improve host clearance mechanisms when added to a standard abdominal lavage solution of normal saline.

### PolyP reagents and saline solutions

PPi_3_ (Sodium trimetaphosphate Na_3_P_3_O_9_) and PPi_6_ (Sodium hexametaphosphate Na_6_(PO_3_)_6_) [*Sigma-Aldrich*] stock solutions (baseline pH 8.0, adjusted to pH 7.2 using HCl) were freshly prepared in sterile TSB or 0.9% NaCl (baseline pH 6.8, adjusted to pH 7.2 using NaOH), and 0.22 µm-filtered. PPi_3_ and PPi_6_ were used individually or as a combined formulation at the concentrations specified for each experiment. Unless otherwise indicated, concentrations of combined PPi3/PPi6 refer to the concentration of each individual component (w/v).

### Bacterial strains and culture conditions

The multidrug-resistant (MDR) *P. aeruginosa* MPAO1-P2 strain was derived from MPAO1-P1, isolated from leaking rat anastomoses ^84,85^. MDR *S. marcescens* was isolated from the spleen of a septic mouse following surgical stress ^70,86^. All strains were stored in 20% glycerol at -80 °C, and freshly plated on TSA before experimentation (12 h, 37°C). Six single colonies per strain were then grown in 2 mL TSB (37 °C, shaking); after 2 h, three cultures with matched OD_600_ (∼0.1) were selected as biological replicates. From each replicate, 10 µL was inoculated into 1 mL TSB containing the different doses of PPi_3_ or PPi_6_ (pH 7.2, 0.22 µm-filtered) or pH- and osmolarity-matched 0.9% NaCl, and 200 µL aliquots were dispensed into Costar 96-well plates. Cultures were incubated at 37°C in a SpectraMax M5 plate reader [*Molecular Devices*] with OD_600_ recorded every 2.5 h for 47.5 h.

### Mouse models

All animal procedures were approved by the Institutional Animal Care and Use Committee at the University of Chicago (IACUC protocol-number: 71744) and conducted in accordance with NIH ^87^ and ARRIVE ^88,89^ guidelines. Male C57BL/6 (8-10-weeks; [*Charles River*]; SPF) were housed under SPF conditions (12 h light/dark cycle, controlled temperature and humidity) and acclimatized for 72 h. During the acute phase of infection, animals were monitored every 2 h for signs of systemic infection (inactivity, piloerection, chromodacryorrhea, impaired mobility). Humane endpoints were predefined as murine sepsis score ≥8 of 15, >20% body-weight loss, or severe distress, followed by euthanasia. Surgical anesthesia was induced with ketamine 80 mg/kg plus xylazine 10 mg/kg IP and analgesia provided with buprenorphine 0.05 mg/kg SC. All procedures were designed and conducted in accordance with the 3R principles, including replacement of animals with alternative *in vitro* studies where feasible, reduction of animal numbers through rigorous experimental design and statistical planning, and refinement of procedures to minimize pain, distress, and invasiveness. For the murine polymicrobial intra-abdominal sepsis and surgical lavage, freshly collected cecal contents from healthy donor mice were pooled, suspended in sterile 0.9% NaCl, and clarified by brief low-speed centrifugation to remove large particulates. The supernatant was adjusted to OD_600_ = 1.0, aliquoted under sterile conditions, stored at -80 °C, and thawed immediately before use. Polymicrobial intra-abdominal sepsis was induced by IP administration of pooled murine cecal slurry supplemented with MDR *P. aeruginosa* P2 and *S. marcescens*. To assess the contribution of MDR pathogens to the lethality of the model, mice received either cecal slurry alone or pathogen-enriched polymicrobial slurry, followed 20 min later by laparotomy and peritoneal lavage with either 0.9% NaCl or 0.25% PPi_3_/PPi_6_-supplemented saline. In subsequent experiments, mice challenged with polymicrobial slurry underwent laparotomy alone or laparotomy with peritoneal lavage using either 0.9% NaCl or PPi_3_/PPi_6_-supplemented saline. Peritoneal lavage consisted of instillation of the respective solution, a standardized dwell period, aspiration, and repositioning of the mice from the dorsal to the ventral position to facilitate evacuation of residual fluid. Fluid evacuation was standardized across all experimental groups, followed by two-layer abdominal closure. Survival was monitored over 36 h. For early antibiotic treatment and surgical source control, 20 minutes after induction of polymicrobial sepsis, mice underwent laparotomy and peritoneal lavage with 0.25% PPi_3_/PPi_6_ without antibiotic treatment or received imipenem/cilastatin (1.5 mg/kg body weight, s.c.) followed by laparotomy and peritoneal lavage with either 0.9% NaCl or 0.25% PPi_3_/PPi_6_-supplemented saline. Survival was monitored over 36 h. For the delayed antibiotic treatment and surgical source control, 20 minutes after induction of polymicrobial sepsis, all mice received empirical antibiotic therapy with cefoxitin (100 mg/kg body weight, s.c.) and an IP injection of either 1 mL 0.9% NaCl or 0.1% PPi_3_/PPi_6_. Four hours after infection, mice underwent laparotomy and peritoneal lavage with 0.9% NaCl without additional antibiotic treatment, then received imipenem/cilastatin (1.5 mg/kg body weight, s.c.) followed by laparotomy and 0.9% NaCl lavage, or received imipenem/cilastatin followed by laparotomy and 0.25% PPi_3_/PPi_6_-supplemented lavage. The latter group received PPi_3_/PPi_6_ during the initial treatment phase. Survival was monitored over 36 h. For the murine macrophage depletion model, peritoneal macrophage depletion was performed by IP administration of liposomal clodronate (200 µL per 20 g body weight) or liposomal PBS 48 h before polymicrobial challenge. Following infection, macrophage-intact mice underwent laparotomy and peritoneal lavage with either 0.9% NaCl or 0.9% NaCl supplemented with 0.25% PPi_3_/PPi_6_, whereas macrophage-depleted mice underwent laparotomy and PPi_3_/PPi_6_-supplemented lavage. Survival was monitored over 48 h. To assess tail-bleeding time and hemolysis assay (systemic hemostasis), the polymicrobial slurry (OD_600_ = 1.0 initially, 1 mL 1.200 dilution IP injected) was administered, and 20 min later, a laparotomy, and lavage with 0.9% NaCl or 0.9% NaCl plus 0.25% PPi_3_/PPi_6_, was carried out followed by abdominal closure. Fifteen minutes later a 5 mm distal tail-tip amputation was performed. The tail was immersed in prewarmed isotonic saline (37 °C) and the time to complete hemostasis was recorded as per a previous publication ^49^. Blood collected in treated in isotonic saline were further treated with 0.1% Triton X for hemolysis assay as describe below. For hemolysis quantification, whole blood collected during tail-bleeding was challenged with 0.1% Triton X-100 (30 min, RT), centrifuged, and supernatant absorbance at 410nm measured (SpectraMax M5). To assess local hemostasis via intraabdominal hepatic bleeding time, mice were challenged with IP polymicrobial slurry (OD_600_ = 1.0 initially, 1 mL IP injection of a 1:200 dilution), and underwent 20 minutes later mice laparotomy and 30% left-lobe hepatectomy ^51^, then were then immediately lavaged with 0.9% NaCl or 0.25% PPi_3_/PPi_6_ (37 °C). The time to complete hemostasis of the cut edge of the liver was recorded.

### Sample collection from murine experiments and serial dilution

At 48 h post infection, blood (cardiac puncture), peritoneal fluid (wash with 300 µL sterile PBS and 100 ul collected), liver, and spleen were collected for bacterial quantification; tissues were snap-frozen and stored at -80 °C. Blood, liver, and spleen homogenates (100 µL) were serially diluted and plated on Tryptic Soy agar plates [*BD Difco*], and CFU were enumerated at 24 h.

### Antibiotic-mediated bacterial growth suppression

The effects of combined PPi_3_/PPi_6_ on antibiotic-mediated growth suppression were assessed in MDR *P. aeruginosa* P2 and *S. marcescens*. Three independent colonies of each bacterial strain were isolated from overnight culture plates, individually inoculated into 2 mL of TY broth, and grown to the mid-logarithmic phase. Serial dilutions of cefoxitin (62.5, 125, 250, 500 µg/mL) and imipenem/cilastatin (0.05, 0.125, 0.250 µg/mL) [*Frensenius Kalbi, Lake Zurich IL USA*] were prepared in TY broth in the presence or absence of 0.25% PPi_3_/PPi_6_. Following bacterial density normalization (OD_600_ = 0.1) and inoculation, cultures were incubated for 12 h, and bacterial growth was quantified by measuring OD_600_.

### *In vitro* Biofilm formation

*P. aeruginosa* P2 and *S. marcescens* were grown 47.5 h in 96-well plates (TSB ± PPi_3_ (0.25-0.5% w/v), PPi_6_ (0.25-0.5% w/v), or PPi_3_/PPi_6_ (0.25% w/v), washed 3x with 200 µL H_2_0, stained with 200 µL 0.1% crystal violet (1 h, RT), washed 3x, dye solubilized in 70% ethanol (15 min, gentle agitation), and absorbance read at 590 nm (SpectraMax M5), normalized to prewash OD_600_.

### Murine peritoneal cell culture

Murine resident peritoneal macrophages were harvested by first injecting 4% sodium thioglycolate IP (1 mL; [*Sigma-Aldrich*]), and then after 72 h, the peritoneum was lavaged with 10 mL ice-cold PBS plus 2% FBS. Samples were then pelleted, washed twice, and cultured in DMEM plus 10% heat-inactivated FBS, gentamicin (50 µg/mL), and M-CSF (20 ng/mL) ([*Sigma-Aldrich*]; [*Gibico^TM^*]) for 7 days. Adherent cells were then harvested, counted, replated at 1x10^5^ cells per well in 96-well plates, washed after 2 h to remove non-adherent cells, and used for functional assays.

### Macrophage phagocytosis and killing assays

Thioglycolate-elicited peritoneal macrophages (7 d in DMEM plus 10% FBS and M-CSF, see above) were seeded at 1x10^5^ per well, infected at MOI 1:100 with polymicrobial cecal slurry spiked with *P. aeruginosa* P2 and *S. marcescens*, treated after 10 min with 0.05% PPi_3_ plus 0.05% PPi_6_ or media alone, extracellular bacteria eliminated with gentamicin (100 µg/mL, 30 min), lysed with 0.1% Triton X-100, and serial dilutions plated on tryptic soy agar (TSA) to quantify CFU for phagocytic uptake (20 min) and intracellular killing (1 h).

### Extraction of human platelet-derived polyphosphate-containing material

Human platelet concentrates containing approximately 3 x 10^11^ platelets per unit were pooled from three units, yielding approximately 1 x 10^12^ platelets. These were outdated platelets from the blood bank provided free to us from the blood bank. Platelet concentrates were subjected to repeated freeze-thaw cycles to induce platelet lysis. Platelet lysates were mixed with 20 mL of acid phenol:chloroform alcohol (125:24:1, pH 4.5; [*Invitrogen, Thermo Fisher Scientific*] and further disrupted by ultrasonication using a *Fisher Scientific Ultrasonic Processor* (120 W, 20 kHz) at 40% amplitude with pulsed sonication (55 s on and 10 s off). Following sonication, 20 mL of chloroform was added, samples were mixed, and phase separation was achieved by centrifugation at 8,000 rpm for 20 min. The upper aqueous phase was recovered and dehydrated at 37 °C for 72 h until completely dry. The resulting residue was collected, weighed, and reconstituted in nuclease-free water.

### Molecular-weight fractionation of human platelet-derived extracts

Reconstituted platelet-derived extracts were fractionated using Amicon Ultra 2-mL centrifugal filters [*MilliporeSigma*] with a molecular-weight cutoff of 3 kDa. Three preparations were obtained: an unfractionated extract, a <3-kDa ultrafiltrate enriched for lower-molecular-weight species, and a ≥3-kDa retentate containing higher-molecular-weight species.

### Alkaline phosphatase digestion and inorganic phosphate quantification

Phosphatase-sensitive phosphate-containing compounds in the unfractionated platelet-derived extract were quantified using the Malachite Green Phosphate Assay Kit [*Sigma-Aldrich*] before and after enzymatic digestion with calf intestinal alkaline phosphatase [*Sigma-Aldrich*]. Enzymatic digestion was performed overnight (∼16 hours) in 15 mM Tris-HCl buffer supplemented with 10 mM MgCl_2_. Inorganic phosphate was quantified at extract concentrations of 25, 50, and 100 ng/µL. The increase in detectable inorganic phosphate following digestion was used as an indicator of enzymatically hydrolyzable phosphate-containing material.

### Bacterial growth kinetics following exposure to human platelet-derived fractions

The biological activity of human platelet-derived fractions was assessed in *P. aeruginosa* P2 and *S. marcescens*. The sterile-filtered unfractionated extract, <3-kDa ultrafiltrate, and ≥3-kDa retentate were individually supplemented into TY broth at a final concentration of approximately 0.5% (w/v). Mid-logarithmic bacterial cultures were inoculated into TY broth containing the respective platelet-derived fractions or TY broth alone. Aliquots of 200 µL were transferred into sterile 96-well microplates. Bacterial growth was quantified by serial OD_600_ measurements over 48 h for *P. aeruginosa* P2 and 46 h for *S. marcescens*. Growth kinetics were evaluated at 4-h and 2-h intervals, respectively. Cumulative bacterial growth was quantified as the area under the growth curve (AUC). For direct comparisons between the <3-kDa ultrafiltrate and ≥3-kDa retentate, AUC values were normalized to the respective matched TY controls and expressed as relative bacterial growth. Biological and technical replicates are specified in the corresponding figure legends.

### Virulence-associated phenotypes following exposure to human platelet-derived fractions

Pyoverdine production by *P. aeruginosa* P2 was quantified following 48 h of exposure to the unfractionated extract, <3-kDa ultrafiltrate, or ≥3-kDa retentate. Pyoverdine-associated fluorescence was measured using a SpectraMax M5 microplate reader (excitation 405 nm, emission 460 nm) and normalized to the corresponding OD_600_. Biofilm formation by *S. marcescens* was quantified following 72 h of exposure to the <3-kDa ultrafiltrate or ≥3-kDa retentate using crystal violet staining, as described above. Biofilm-associated absorbance (OD_590_) was normalized to the corresponding planktonic bacterial growth (OD_600_).

### Cell culture, cytotoxicity, and cell viability assay

CT26 (murine) and QGP-1 (human) cells were cultured in RPMI plus L-glutamine, 10% FBS, and gentamicin (50 µg/mL); SKOV3ip (human) cells in DMEM (4.5 g/L glucose, L-glutamine, sodium pyruvate) plus 10% FBS, 1x MEM non-essential amino acids, 2x MEM vitamins, and 1% penicillin-streptomycin. Cells were passaged using 0.25% trypsin–EDTA before reaching confluence. NIH/3T3 fibroblasts were cultured in DMEM plus 10% FBS, 1x MEM, and 10 mM APTES; murine intestinal epithelial cells in DMEM plus 10% FBS, 0.02% insulin, and gentamicin (50 µg/mL). All cells were maintained at 37°C, 5% CO₂, used within 10 passages after thawing, and confirmed mycoplasma negative. Dose-dependent cytotoxicity of ultra-short-chain polyphosphates was assessed using the Cell Counting Kit-8 (CCK-8; *APExBIO*). Primary murine intestinal epithelial cells, NIH/3T3 fibroblasts, and primary murine peritoneal macrophages were seeded at 5 x 10^4^ cells per well in 96-well plates. Cells were treated with PPi_3_/PPi_6_ (0.05-0.25%, wt/vol), with the CCK-8 reagent added concurrently at the start of treatment. Cells were incubated for 4 hours, after which absorbance was measured at 450 nm using a SpectraMax M5 microplate reader. Optical density values were used as a surrogate measure of metabolically active viable cells. In cancer cells, cell viability was measured using CellTiter-Glo® 2.0 [*Promega Corporation*] in cells seeded at 5x10^4^ per well in 96-well plates and treated for 16 h with PPi_3/_PPi_6_ (0.01-0.25%) or control (corresponding culture media), followed by reagent addition (10 min, RT), and luminescence measurement (SpectraMax M5) as a surrogate of viable metabolically active cells.

### Serum phosphate measurements

Serum phosphate was measured using the PiPer™ Phosphate or Pyrophosphate Assay Kit [*Invitrogen*] from whole blood collected hourly for 5 h (Ex 530 nm, Em 590 nm; SpectraMax M5) following IP polymicrobial challenge (OD_600_ = 1.0 initially,1 mL IP injection of a 1:200 dilution), laparotomy, and peritoneal lavage with 0.9% NaCl or 0.25% PPi_3_ plus 0.25% PPi_6_.

### Statistical analysis

Data were analyzed in Microsoft Excel and GraphPad Prism v11.1.0 (*GraphPad Software*). Sample sizes, numbers of biological and technical replicates, and independent experimental replicates are specified in the respective figure legends. Data are presented as mean ± standard error of the mean (SEM), mean ± standard deviation (SD), or geometric mean with 95% confidence intervals (CI), as indicated. Survival probabilities were estimated using the Kaplan-Meier method and compared using the log-rank (Mantel–Cox) test to account for differences in survival over time. Holm-Sídák correction was applied to control the FWER across multiple pairwise survival comparisons. Ordinary one-way analysis of variance (ANOVA) was used to compare multiple groups involving a single experimental factor, whereas two-way ANOVA was applied to evaluate the main effects of two experimental factors and their interaction. Two-way repeated-measures (RM) ANOVA was used to account for within-subject or within-sample dependencies in longitudinal measurements and analyses across anatomical compartments. Post hoc comparisons following one-way ANOVA were performed using Tukey’s test or Benjamini-Krieger-Yekutieli correction, whereas two-way ANOVA and two-way RM ANOVA were followed by Šídák’s or Tukey’s post hoc tests or Benjamin-Krieger-Yekutieli correction, as applicable. Tukey’s and Šídák’s tests were used to control the family-wise error rate (FWER) for pairwise and selected comparisons, respectively. The two-stage step-up method of Benjamini, Krieger, and Yekutieli was applied to control the false discovery rate (FDR) while retaining statistical power across multiple treatment conditions, concentrations, and time points. Cumulative bacterial growth was quantified as the area under the curve (AUC) to account for differences in growth dynamics throughout the observation period. To distinguish direct treatment-associated effects on biofilm formation from those attributable to differences in bacterial growth, multivariable least-squares regression was performed using biofilm-associated absorbance (OD_590_) as the dependent variable, planktonic bacterial growth (OD_600_) as a covariate, and treatment as the categorical predictor. Regression coefficients (β), P values, and coefficients of determination (R^2^ or adjusted R^2^) were calculated. CFU values were log_10_-transformed before statistical analysis to account for differences in bacterial burden spanning several orders of magnitude. Bacterial dissemination across anatomical compartments was analyzed using two-way RM ANOVA with Tukey’s post hoc test, whereas intracellular bacterial burden in peritoneal macrophages was compared using Welch’s unpaired t-test. Welch’s unpaired t-test was used for parametric two-group comparisons without assuming equal variances. When parametric assumptions could not be justified, the Mann-Whitney U test was used for two-group comparisons and the Kruskal-Wallis test followed by Dunn’s post hoc test for multiple-group comparisons. All statistical tests were two-sided where applicable. *P* values, multiplicity-adjusted *P* values, or FDR-adjusted *q* values <0.05 were considered statistically significant.

**Supplementary Figure 1.** Ultra-short-chain PPi_3_ and PPi_6_ differentially modulate planktonic growth and suppress biofilm formation independently of growth in MDR *P. aeruginosa* P2 and *S. marcescens* in vitro.

**Supplementary Figure 2.** Human platelet-derived polyphosphate-containing fractions differentially modulate planktonic growth of MDR *P. aeruginosa* P2 and *S. marcescens*.

**Supplementary Figure 3.** PPi_3_ and PPi_6_ exposure does not alter systemic or local hemostasis *in vivo*.

**Supplementary Table 1**. Additional pairwise comparisons of bacterial growth during antibiotic exposure in the presence or absence of ultra-short-chain polyphosphates (PPi_3_/PPi_6_), related to Figure 2.

## Acknowledgements

We thank Prof. Ernst Lengyel for providing the human metastatic ovarian cancer cell line SKOV3ip, and Prof. Xavier Keutgen for providing the human QGP-1 pancreatic neuroendocrine cell line. K.C. acknowledges support from the German Research Foundation (DFG) through the Walter Benjamin Program [CI 469/2-1; 552519942].

## Funding

This study was partially funded by NIH R01-GM062344-25 (J.C.A). K.C. was funded by the German Research Foundation (DFG) through the Walter Benjamin Program [CI 469/2-1; 552519942].

## Author contributions

Conceptualization: S.H., K.C., O.Z., J.C.A.; Methodology: S.H., K.C., O.Z., J.C.A; Investigation: S.H., K.C., J.A., V.K., A.K.; Visualization: K.C..; Funding: J.C.A., K.C.; Project administration: S.H., K.C.; Supervision: S.H.,O.Z, C.R-S., J.C.A.; Writing – original draft: K.C, J.C.A.; Writing – review & editing: S.H., C.R-S., J.A., G.S., A.K. V.K., L.S., C.W., H.vG., O.Z.

## Competing interest

Dr. Alverdy is the founder and chief research officer of Covira and 32 Biosciences corporation which is a University of Chicago startup company focused on commercializing CS0003, a novel compound that is not a short chain polyphosphate.

## Data and code availability

The data supporting the findings of this study are presented within the manuscript.

