## Supplementary Information for "Ultra-short-chain polyphosphate irrigation modulates host-pathogen interactions and improves survival in lethal intra-abdominal sepsis"

### Supplementary Figure 1.

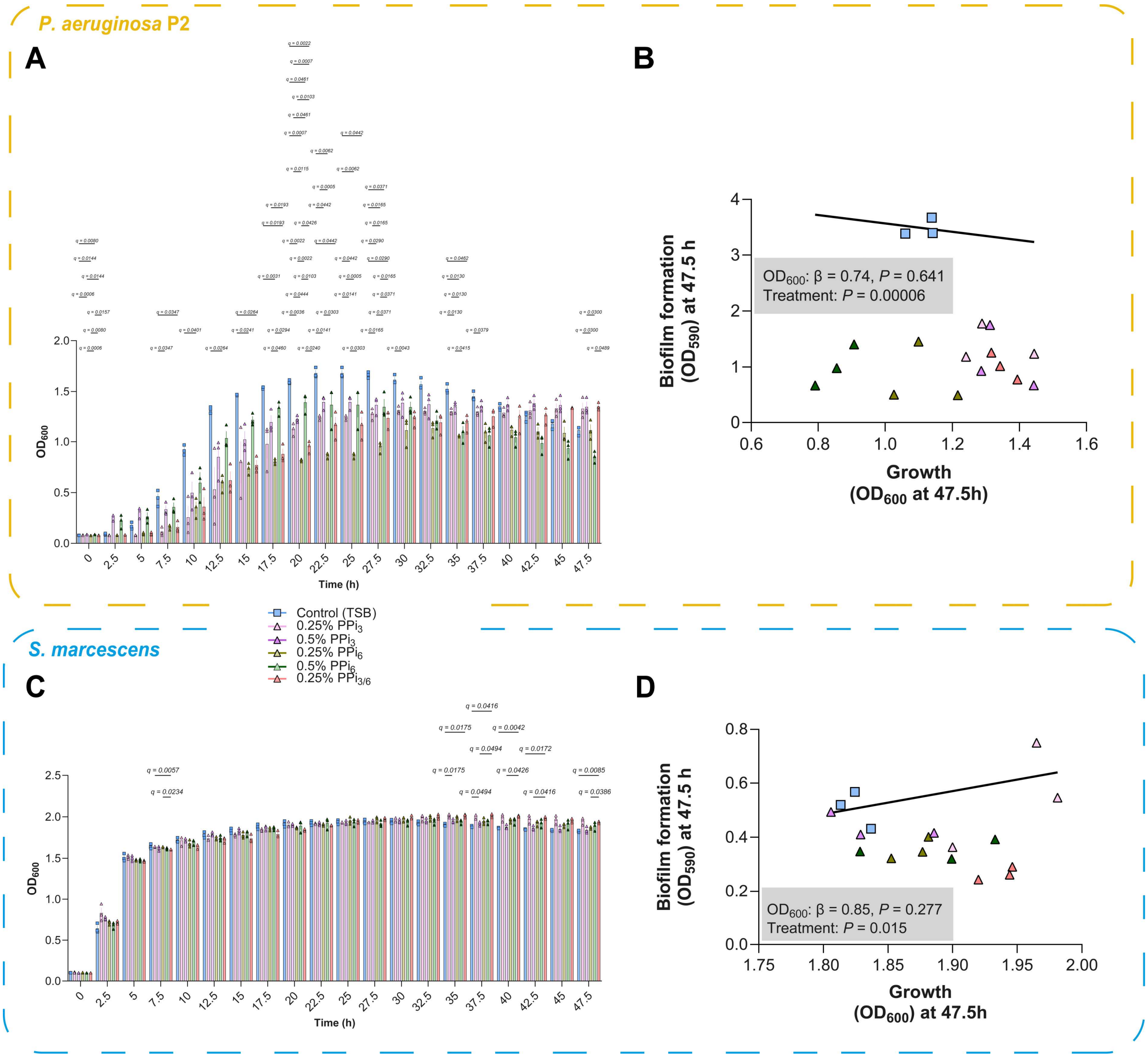



**Supplementary Figure 1. Ultra-short-chain $PPi_3$ and $PPi_6$ differentially modulate planktonic growth and suppress biofilm formation independently of growth in MDR *P. aeruginosa* P2 and *S. marcescens* in vitro. (A)** Planktonic growth of *P. aeruginosa* P2 over 47.5 h in TSB or in TSB with $PPi_3$ (0.25%, 0.5%), $PPi_6$ (0.25%, 0.5%), or the combined formulation (0.25% $PPi_3$ + 0.25% $PPi_6$); n = 3 biologic replicates per group, each assessed in 4 technical replicates. **(B)** Biofilm formation of *P. aeruginosa* P2 after 47.5 h in TSB or in TSB with $PPi_3$ (0.25%, 0.5%), $PPi_6$ (0.25%, 0.5%), or 0.25% $PPi_3$ + 0.25% $PPi_6$. Multivariable least-squares regression using $OD_{590}$ as the outcome and $OD_{600}$ as a covariate was used to assess growth-independent inhibition of biofilm formation across all PPi treatment conditions; n = 3 biologic replicates per group, each assessed in 4 technical replicates. **(C)** Planktonic growth of *S. marcescens* over 47.5 h in TSB or in TSB with $PPi_3$ (0.25%, 0.5%), $PPi_6$ (0.25%, 0.5%), or the combined formulation (0.25% $PPi_3$ + 0.25% $PPi_6$); n = 3 biologic replicates per group, each assessed in 4 technical replicates. **(D)** Biofilm formation of *S. marcescens* after 47.5 h in TSB or in TSB with $PPi_3$ (0.25%, 0.5%), $PPi_6$ (0.25%, 0.5%), or 0.25% $PPi_3$ + 0.25% $PPi_6$. Multivariable least-squares regression using $OD_{590}$ as the outcome and $OD_{600}$ as a covariate was used to assess growth-independent inhibition of biofilm formation by $PPi_3$, $PPi_6$ and the combination of both agents; n = 3 biologic replicates per group, each assessed in 4 technical replicates. Statistical analysis by two-way RM ANOVA with Benjamini-Krieger-Yekutieli correction ([A], [C]) and multivariable least-squares regression ([B], [D]). Error bars show ± SEM ([A], [C]).

### Supplementary Figure 2.

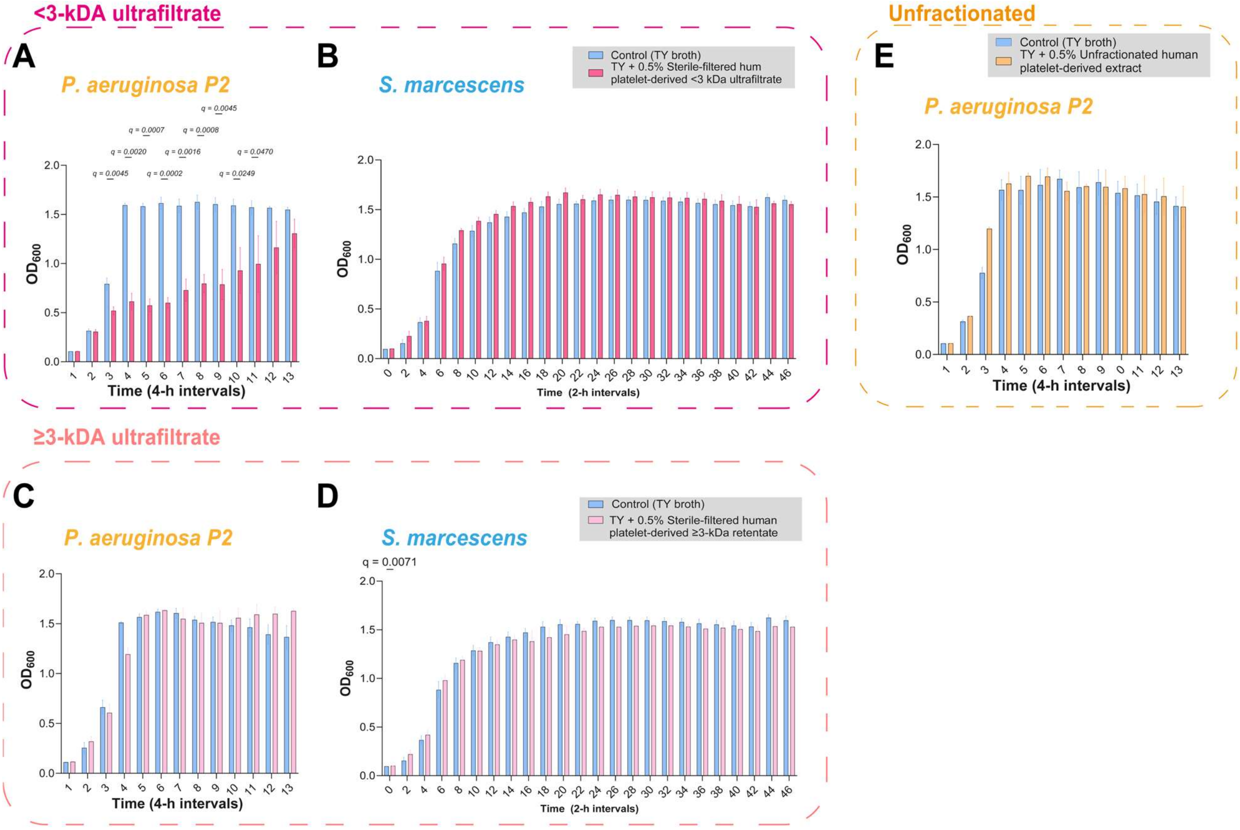


**Supplementary Figure 2. Human platelet-derived polyphosphate-containing fractions differentially modulate planktonic growth of MDR *P. aeruginosa* P2 and *S. marcescens*. (A)** Planktonic growth of *P. aeruginosa* P2 over 48 h in TY (tryptone yeast) broth or TY supplemented with 0.5% sterile-filtered human platelet-derived <3-kDa retentate. Growth kinetics are shown at 4-h intervals; n = 3 biologic replicates per group, each assessed in 3 technical replicates. **(B)** Planktonic growth of *S. marcescens* over 46 h in TY broth or TY supplemented with 0.5% sterile-filtered human platelet-derived <3-kDa retentate. Growth kinetics are shown at 42h intervals; n = 3 biologic replicates per group, each assessed in 3 technical replicates. **(C)** Planktonic growth of *P. aeruginosa* P2 over 48 h in TY broth or TY supplemented with 0.5% sterile-filtered human platelet-derived ≥3-kDa retentate. Growth kinetics are shown at 4-h intervals; n = 3 biologic replicates per group, each assessed in 3 technical replicates. **(D)** Planktonic growth of *S. marcescens* over 46 h in TY broth or TY supplemented with 0.5% sterile-filtered human platelet-derived ≥3-kDa retentate. Growth kinetics are shown at 42h intervals; n = 3 biologic replicates per group, each assessed in 3 technical replicates. **(E)** Planktonic growth of *P. aeruginosa* P2 over 48 h in TY broth or TY supplemented with 0.5% sterile-filtered unfractionated human platelet-derived extract. Growth kinetics are at 4-h intervals. n = 2 biologic replicates per group, each assessed in 2 technical replicates. Statistical analysis by two-way RM ANOVA with Benjamini-Krieger-Yekutieli correction for growth kinetics ([A-E]). Data are presented as mean ± SEM.

### Supplementary Figure 3.

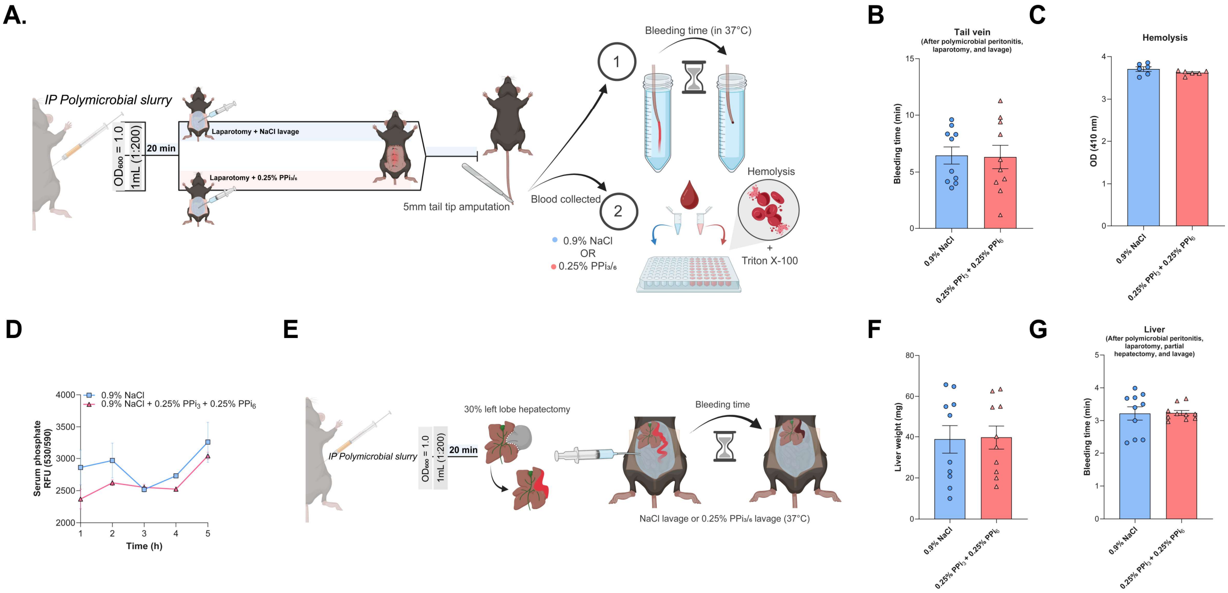



**Supplementary Figure 3. $PPi_3$ and $PPi_6$ exposure does not alter systemic or local hemostasis *in vivo*. (A)** Schematic overview of the murine peritonitis model. Mice were infected with IP with the standard test polymicrobial slurry, followed by laparotomy and peritoneal lavage with either 0.9% NaCl or the combined solution of 0.25% $PPi_3/PPi_6$ in normal saline. Systemic hemostasis was assessed by tail vein bleeding time at 37 °C. To quantify the amount of bleeding, whole blood collected from the tail vein sampling of mice lavaged with 0.9% NaCl ± 0.25% $PPi_3/PPi_6$ was challenged with 0.1% Triton X-100. **(B)** Tail vein bleeding time (min) after lavage with 0.9% NaCl or 0.25% $PPi_3/PPi_6$ ; n = 10 per group (pooled from 2 replicates). **(C)** Hemolysis of whole blood, measured as $OD_{410}$; n = 6 per group (pooled from 2 replicates). **(D)** Circulating serum phosphate concentrations measured every hour for 5 h following polymicrobial peritonitis, laparotomy, and peritoneal lavage with either 0.9% NaCl or 0.25% $PPi_3/PPi_6$ in normal saline; n = 3 mice per group. **(E)** Schematic overview of the 30% left lobe hepatectomy model. Following murine polymicrobial peritonitis, laparotomy, standardized 30% left-lobe hepatectomy, and peritoneal lavage with either 0.9% NaCl or 0.25% $PPi_3/PPi_6$ local bleeding time (min) was measured. **(F)** Weight of resected liver tissue (mg); n = 10 per group (pooled from 2 replicates). **(G)** Bleeding time at the hepatic resection margin (min); n = 10 per group (pooled from 2 replicates). Statistical analysis by Mann-Whitney U test [B], Welch t-test ([C], [E], [F]), and two-way RM-ANOVA with Benjamini-Krieger-Yekutieli correction ([D]. Error bars show ± SEM ([B], [C], [D], [F], [G]). *Created in BioRender. Cira, K. (2027) https://BioRender.com/2h2kbgr* ([A], [E]).

**Supplementary Table 1**. **Additional pairwise comparisons of bacterial growth during antibiotic exposure in the presence or absence of ultra-short-chain polyphosphates (PPi3/PPi6), related to Figure 2.**

| Pathogen | Antibiotic | Group 1 (μg/mL) | Group 2 (μg/mL) | Adjusted q value |
| --- | --- | --- | --- | --- |
| *P. aeruginosa* P2 | Cefoxitin | 62.5 + $PPi_3/PP_{i6}$ | 125 + $PPi_3/PP_{i6}$ | 0.0019 |
| | | 62.5 + $PPi_3/PP_{i6}$ | 250 + $PPi_3/PP_{i6}$ | 0.0013 |
| | | 62.5 + $PPi_3/PP_{i6}$ | 500 + $PPi_3/PP_{i6}$ | 0.0007 |
| | | 125 (control) | 250 (control) | 0.0346 |
| | | 125 (control) | 500 (control) | 0.0361 |
| | | 125 (control) | 500 + $PPi_3/PP_{i6}$ | <0.0001 |
| *P. aeruginosa* P2 | Imipenem/ Cilastatin | 0.05 + $PPi_3/PP_{i6}$ | 0.125 + $PPi_3/PP_{i6}$ | <0.0001 |
| | | 0.05 + $PPi_3/PP_{i6}$ | 0.250 + $PPi_3/PP_{i6}$ | <0.0001 |
| | | 0.05 (control) | 0.250 (control) | <0.0001 |
| | | 0.125 (control) | 0.250 (control) | <0.0001 |
| *S. marcescens* | Cefoxitin | 125 (control) | 250 (control) | 0.0206 |
| | | 125 + $PPi_3/PP_{i6}$ | 250 + $PPi_3/PP_{i6}$ | <0.0001 |
